# Role of an asymmetric RING trimer in peroxisomal protein import

**DOI:** 10.64898/2026.12.29.777257

**Authors:** Yingjie Zhang, Wenjing Li, Yingjie Ning, Zhihe Cao, Yanhuan Zhang, Peng Xu, Suyu Yue, Jingpeng Ge, Suwen Zhao, Min Zhuang

**Author notes:** equal contribution (Yingjie Zhang, Wenjing Li, Yingjie Ning). co-Correspondence author, To whom correspondence should be addressed.

## Abstract

Peroxisomal proteins are imported into peroxisomal matrix as cargo of the receptor protein PEX5, which recycles between peroxisome matrix and cytoplasm. Peroxisome biogenesis disorders can arise from mutations in PEX2, PEX10, or PEX12, the three subunits of the ubiquitin ligase complex, which catalyzes the ubiquitination of the PEX5 essential for its recycling. PEX2/10/12 ubiquitinates PEX5 in a site-specific manner, yet the molecular basis for its specificity and pathogenic mechanisms remains unclear. Here we combine structural, biochemical and cellular function studies, reveal that the RING domains in human PEX2, 10 and 12 form a trimer whose integrity and geometric restriction relative to the transmembrane region are essential for peroxisomal protein import. Within the trimer, each RING domain plays a distinct role during peroxisomal protein import: PEX10 performs the catalytic ubiquitin ligase activity, PEX12 activates PEX10, and PEX2 spatially constrains the otherwise promiscuous ligase activity. These findings reveal how precise spatial organization transforms a general ubiquitin ligase into a specific enzyme, providing insights into the molecular basis of peroxisome biogenesis disorders.

## INTRODUCTION

Peroxisomes are single membrane-bound organelles found in most eukaryotic cells that perform essential metabolic functions^1,2^, including lipid metabolism^3,4^, amino acid catabolism^5,6^, and reactive oxygen species detoxification^7^. Peroxisomal matrix enzymes are synthesized in the cytoplasm and imported post-translationally^8^. Cargo proteins containing peroxisomal targeting signals (PTS) are recognized by cytosolic receptors PEX5 or PEX5/PEX7 complex, forming receptor-cargo complexes that are recruited to peroxisomes via PEX14 and translocated through a nuclear pore-like conduit formed by PEX13^9–13^. Following cargo delivery, PEX5 is recycled to the cytosol through an ATP- and ubiquitin-dependent process^14–17^.

Ubiquitination at a conserved Cys (C11 in human) on PEX5 drives its retrotranslocation and recycling, enabling peroxisomal protein import^18–21^. This modification is catalyzed by a peroxisomal ubiquitin ligase complex comprising PEX2, PEX10, and PEX12^22^. Each subunit contains an N-terminal transmembrane domain and a C-terminal RING domain. The transmembrane segments assemble into a channel that serves as the retrotranslocation path for PEX5 recycling^23^. The N-terminal region of PEX5 threads through this channel to reach the cytosolic side^21^, where RING domain-mediated ubiquitination enables PEX5 extraction by the AAA-ATPases PEX1 and PEX6^24,25^. Unlike typical ubiquitin ligases that require only one RING domain, peroxisome function depends on all three RING domains in the PEX2/10/12 complex. This is underscored by the identification of pathogenic missense mutations in each RING domain associated with peroxisome biogenesis disorders (PBDs), indicating that each domain plays a distinct and essential role^26–28^.

Studies in yeast and plants suggest that different RING domains pair with specific E2 ubiquitin-conjugating enzymes to determine PEX5 ubiquitination outcomes. In the canonical ubiquitin cascade, ubiquitin is activated by an E1 enzyme, transferred to the catalytic cysteine of an E2, and then conjugated to substrate through E2-RING interaction^29^. In yeast, Pex5 poly-ubiquitination is mediated by Pex10 paired with the E2 Ubc4 (human orthologs UBE2D family), while mono-ubiquitination depends on Pex2 or Pex12 to pair with the specialized E2 Pex4^19,23,30,31^. Of these two modifications, Pex4-dependent ubiquitination of Pex5 at a conserved cysteine is essential for peroxisomal protein import. Mammalian cells lack Pex4 homologs but retain both the conserved PEX2/10/12 complex and the conserved Cys on PEX5. Given this difference, mechanistic insights derived from yeast cannot be directly translated to human cells. Human PEX10 is enzymatically active and functions with UBE2D family to mediate PEX5 ubiquitination in vitro^32^. However, whether this activity is essential for peroxisomal protein import remains unclear. Other unresolved questions include whether human cells employ an as-yet-unidentified, dedicated E2 enzyme and how PEX2 contributes to PEX5 ubiquitination.

In this study, we found that in addition to the integrated transmembrane region of the PEX2/10/12 complex, the three RING domains are also tethered as a bundle. The formation of the RING trimer is critical for efficient peroxisomal protein import as mutations disrupting RING trimer impaired peroxisomal import. We found human PEX10 RING is the principal catalytic unit of PEX2/10/12 complex during peroxisomal protein import. Disrupting the E2-binding of PEX10, but not that of PEX2, impaired peroxisomal protein import. A systematic E2 screen revealed no requirement for a dedicated E2 enzyme and demonstrated that all functional E2s identified in the screen acted through PEX10. We further show that the precise positioning of the E2 relative to the ubiquitin-acceptor cysteine of PEX5 is critical for import. We propose PEX2 RING plays a structural role by limiting the geometry of PEX10 RING for site specific ubiquitination. Overall, these findings provide a mechanistic explanation for how human cells sustain peroxisomal protein import in the absence of Pex4 and reveal a division of labor between the RING domains of a heterotrimeric ubiquitin ligase.

## RESULTS

### A RING trimer independent of the transmembrane region

To study human PEX2/10/12 activity *in vitro*, we co-expressed the cytosolic regions from human PEX2, PEX10, and PEX12, each bearing different affinity tags (**Fig. 1a**), and isolated the complex using tandem affinity purification. This stringent dual-tag purification successfully captured all three protein components, providing strong evidence for a cytosolic trimer. Size-exclusion chromatography coupled with multi-angle light scattering (SEC-MALS) confirmed this finding, with a measured molecular weight of 73.5 kDa closely matching the predicted 76.4 kDa for the tagged complex (**Fig. 1b**). After removing tags through proteolytic cleavage, SEC-MALS analysis again confirmed the stable trimer (**Fig. 1c**).

**Figure 1.**
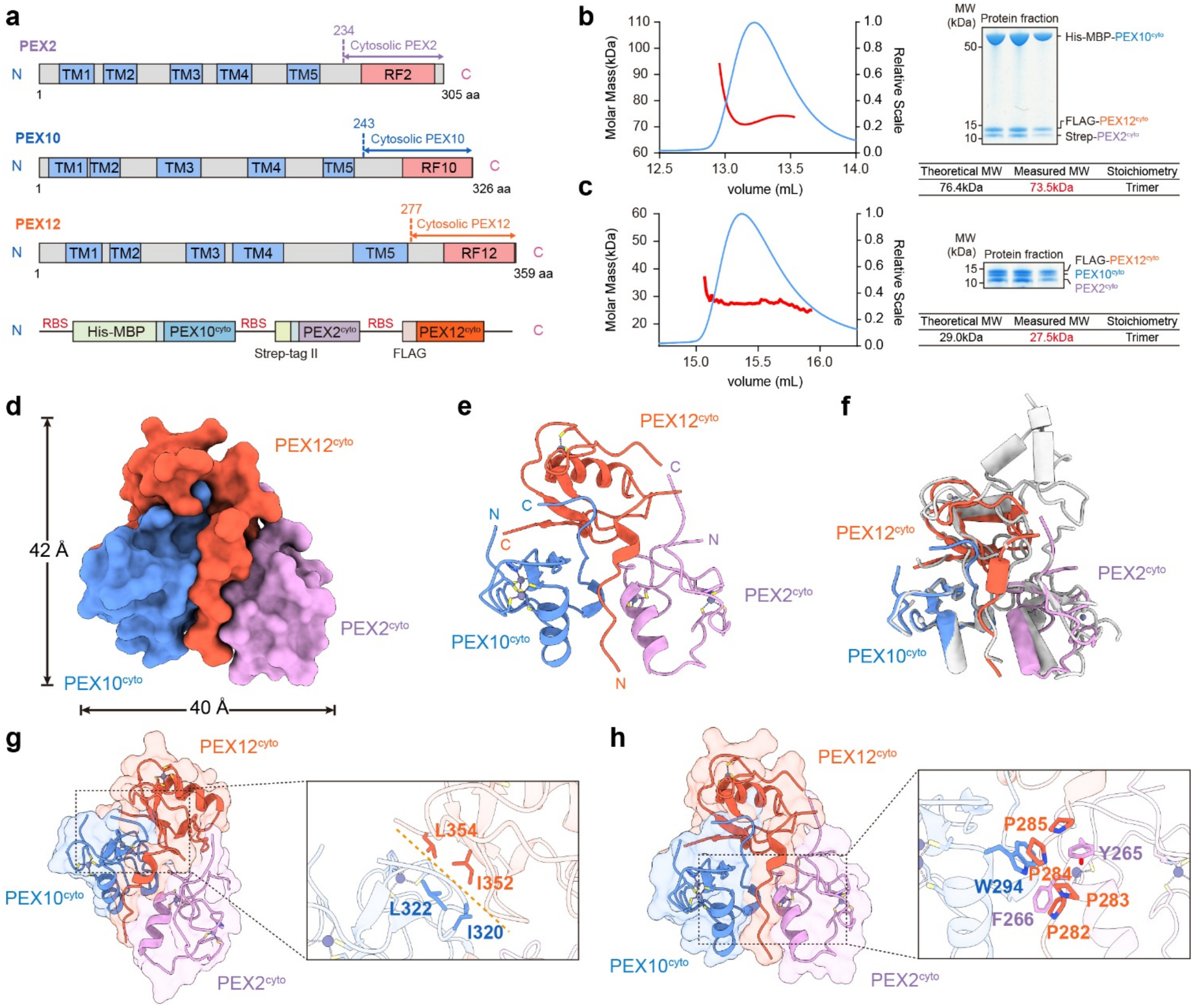
The structure of the PEX2/10/12 trimeric RING complex. **(a)** Domain organization of PEX2, PEX10, and PEX12 and the design of expression constructs. Schematic representation of full-length human PEX2, PEX10, and PEX12, each containing five transmembrane (TM) helices and a cytosolic C-terminal RING finger (RF) domain. Truncation positions used to generate the cytosolic domains (PEX2^cyto^, PEX10^cyto^, and PEX12^cyto^) are indicated by dashed lines. The expression construct used for the co-expression of recombinant cytosolic domains in *E. coli* is shown at the bottom, with epitope tags (His-MBP, Strep-tag II, FLAG) fused to each protein. RBS, ribosome binding site. **(b)** SEC-MALS analysis of the tagged PEX2^cyto^/PEX10^cyto^/PEX12^cyto^ complex. The major peak corresponds to a measured molecular weight of ∼73.5 kDa (theoretical MW: 76.4 kDa). Coomassie staining of the peak fractions confirms the presence of His-MBP–tagged PEX10^cyto^, Strep–tagged PEX2^cyto^, and FLAG–tagged PEX12^cyto^. **(c)** SEC-MALS analysis of the PEX2^cyto^/PEX10^cyto^/PEX12^cyto^ complex trimer without large tags. Characterization of a trimeric complex formed by FLAG-PEX12^cyto^, untagged PEX10^cyto^ and PEX2^cyto^. The measured molecular weight (∼27.5 kDa) and the theoretical trimer mass (29.0 kDa) are listed. The protein components in the eluted peak are shown with commassie staining. **(d)** Surface representation of the crystal structure of PEX2^cyto^/PEX10^cyto^/PEX12^cyto^ (PDB: 9XVM). Subunits are colored as follows: PEX10^cyto^ (cornflower blue), PEX12^cyto^ (tomato), and PEX2^cyto^ (plum). Approximate dimensions are indicated. **(e)** Ribbon representation of the crystal structure of the cytosolic trimer. Zinc ions are depicted as gray spheres, and zinc-coordinating residues are illustrated in stick representation. **(f)** Structural superposition of the human PEX2^cyto^/PEX10^cyto^/PEX12^cyto^ complex determined in this study (coloured) with the RING domains of the previously reported thermophilic fungal complex (grey; PDB: 7T92). **(g)** Interface between PEX10^cyto^ and PEX12^cyto^. Key residues involved in the PEX10^cyto^/PEX12^cyto^ interaction are highlighted, with an enlarged view of the interface shown in the inset. **(h)** Interface within the PEX2/10/12^cyto^ trimeric complex. Key residues contributing to the inter-subunit interactions are highlighted in the enlarged view.

To gain molecular insight into the assembly mechanism, we determined the crystal structure of the PEX12^cyto^/PEX10^cyto^/PEX2^cyto^ complex. The structure unambiguously reveals that the three proteins associate in a 1:1:1 stoichiometric ratio (**Fig. 1d**), consistent with SEC-MALS analysis. The electron density map enabled modeling of most cytosolic residues, including the core RING domains and their N-terminal extended regions (residues 240-296 in PEX2, 271-326 in PEX10 and 281-355 in PEX12). Analysis of metal coordination showed that both PEX10 and PEX2 contain canonical RING domains with two zinc atoms, while hPEX12 incorporates a single zinc atom (**Fig. 1e**), consistent with the one zinc-binding site in its RING domain^33^.

The structure reveals an asymmetric architecture in which PEX12^cyto^ occupies a central position, serving as a bridging element between the other two components (**Fig. 1e**). Alignment of the human RING trimer structure with the previously determined full-length *Thermothelomyces thermophilus* PEX2/10/12(TtPEX2/10/12) complex^23^ shows that the RINGs adopt a similar spatial arrangement in both species (**Fig. 1f**). However, it was suggested that TtPEX2/10/12 RING domains function independently, as a monomer and a dimer, to mediate mono- or poly-ubiquitination^23^. Detailed structural analysis revealed two protein-protein interfaces that stabilize the human PEX2/10/12 RING complex. The interface between PEX10 and PEX12 is mediated by hydrophobic interactions, with I320 and L322 from PEX10 interact with I352 and L354 from PEX12 (**Fig. 1g**). This interface resembles other canonical RING dimers^34,35^ (**Supplementary Fig. 1a**). Another interface has a “sandwich-like” configuration, with an extended region immediately preceding the PEX12 RING domain positioned between the α-helices of PEX10 and PEX2 (**Fig. 1h**). A stretch of four consecutive prolines (P282-P285) in PEX12 engage with Y265/F266 in PEX2, and W294 in PEX10 via aromatic stacking. This proline-rich region of PEX12 is required for its biological function^36^ and is conserved across species (**Supplementary Fig. 1b)**, underscoring its importance.

### RING trimer integrity affects peroxisomal protein import

To examine whether trimer integrity is functionally important for peroxisomal protein import, we designed structure-guided mutations to selectively disrupt different interfaces within the complex (**Fig. 2a**). Mutant 1 (M1) contains substitutions at the PEX10-PEX12 dimer interface, while Mutants 2-4 (M2-4) harbor mutations to destabilize the overall trimeric bundle. We expressed these mutants as well as the wild-type protein in cells using a balanced co-expression system to maintain physiological stoichiometry of the three proteins^37^. All mutants were expressed at levels comparable to wild-type proteins (**Fig. 2b**) and properly localized to peroxisomes (**supplementary Fig 2a**), with no effect on peroxisome numbers (**supplementary Fig. 2b**). However, cells expressing any of the RING mutants showed significantly reduced levels of Ub-GFP-SKL (**Fig. 2c and supplementary Fig 2c**), a fluorescent reporter of peroxisomal matrix protein import^38,39^. This indicates that disruption of RING trimer interfaces impairs the import cycling.

**Figure 2.**
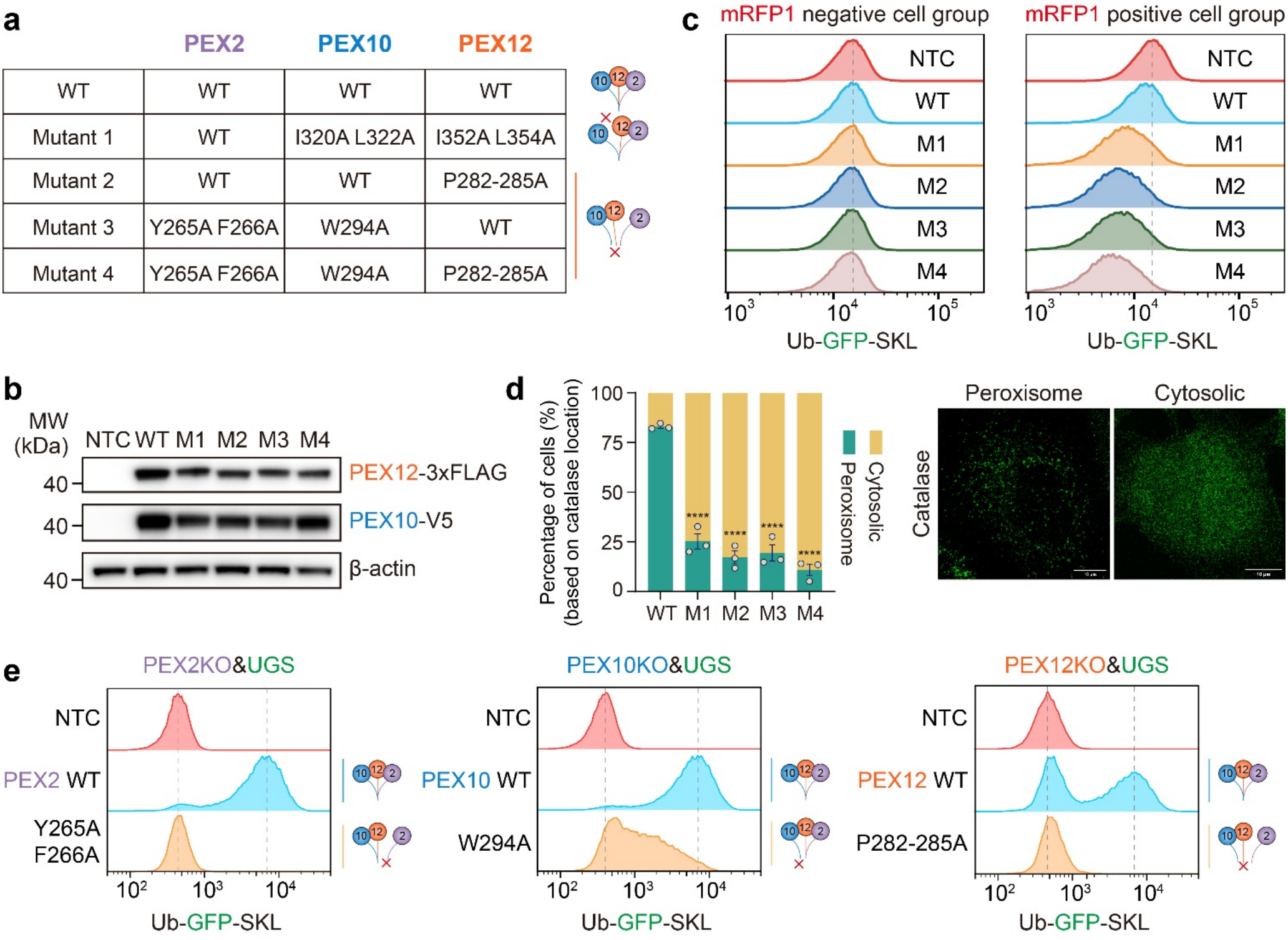
Disrupting the human PEX2/PEX10/PEX12 RING interfaces impairs peroxisomal protein import. **(a)** Summary of PEX2/10/12 interface mutations. Table of amino acid substitutions introduced in PEX10, PEX2, and PEX12. Four complex mutants (Mutant 1–4) were designed to disrupt key interface residues identified from structural analysis. Schematic illustrates the designed disruption effects. **(b)** Immunoblot showing the expression levels of PEX12-3×FLAG and PEX10-V5 in cells transfected with WT PEX2/10/12 or the mutants. **(c)** Flow cytometry analysis of peroxisomal protein import. Histogram plots of Ub-GFP-SKL fluorescence in mRFP1-negative (left, transfection negative) and mRFP1-positive (right, transfection positive) cells transfected with WT or mutant constructs (M1–M4). NTC, Non-Transfected Control. **(d)** Left, quantification of catalase subcellular localization in cells expressing WT or mutant complexes. Bars indicate the percentages of cells exhibiting predominantly peroxisomal (green) or cytosolic (yellow) catalase localization. At least 50 cells were analyzed for each condition. Right, representative confocal immunofluorescence images showing peroxisomal and cytosolic catalase localization. Scale bar, 10 μm. Data are presented as mean ± SEM from three independent biological replicates. Statistical significance was determined by one-way ANOVA followed by Dunnett’s multiple-comparisons test, with WT-expressing cells as the reference group (****P < 0.0001). **(e)** Flow cytometry assessment of Ub-GFP-SKL import in PEX2, PEX10, or PEX12 knockout HeLa cells expressing either WT or interface-disrupting variants.

To extend these findings to endogenous peroxisomal proteins, we examined the localization of catalase, a bona fide peroxisomal matrix enzyme. Consistent with the Ub-GFP-SKL results, cells expressing RING mutants exhibited increased cytosolic distribution of catalase rather than the characteristic punctate peroxisomal pattern (**Fig. 2d**).

To rigorously establish the requirement for RING trimer integrity without endogenous protein interference, we generated a construct that knocked out endogenous *pex* gene while expressing either wild-type or trimer-disruption mutants. Replacing endogenous PEX2 with PEX2 Y265A/F266A, which dissociates the PEX2 RING from the PEX10/12 dimer, abolished peroxisomal import. Similarly, PEX10 W294A impaired peroxisomal import, and the PEX12 proline mutant eliminated the Ub-GFP-SKL signal (**Fig. 2e**). These results confirm that the “sandwich-like” interface (**Fig. 1h**) is essential for peroxisomal protein import.

### PEX10 RING is the primary catalytic unit in the RING trimer

To understand the function of RING trimer, we set up the auto-ubiquitination assay in vitro. Each RING or RING complex was purified individually and buffer-exchanged to the same buffer for comparison (**Fig. 3a**). MBP tag on PEX10 was reserved to serve as the target for self-ubiquitination. In the presence of ubiquitin conjugating enzyme UBE2D2, the PEX10/12 RING dimer showed significantly enhanced activity than PEX10 RING alone, while the PEX2/10/12 RING trimer demonstrated an even stronger enzymatic activity (**Fig. 3b**). We also measured the E2 discharge rate in the presence of different E3 complexes (**Fig. 3c**). Similar to the self-ubiquitination assay, the presence of PEX12 and PEX2 RINGs further stimulated E2 discharge comparing to PEX10 RING alone (**Fig. 3d**).

**Figure 3.**
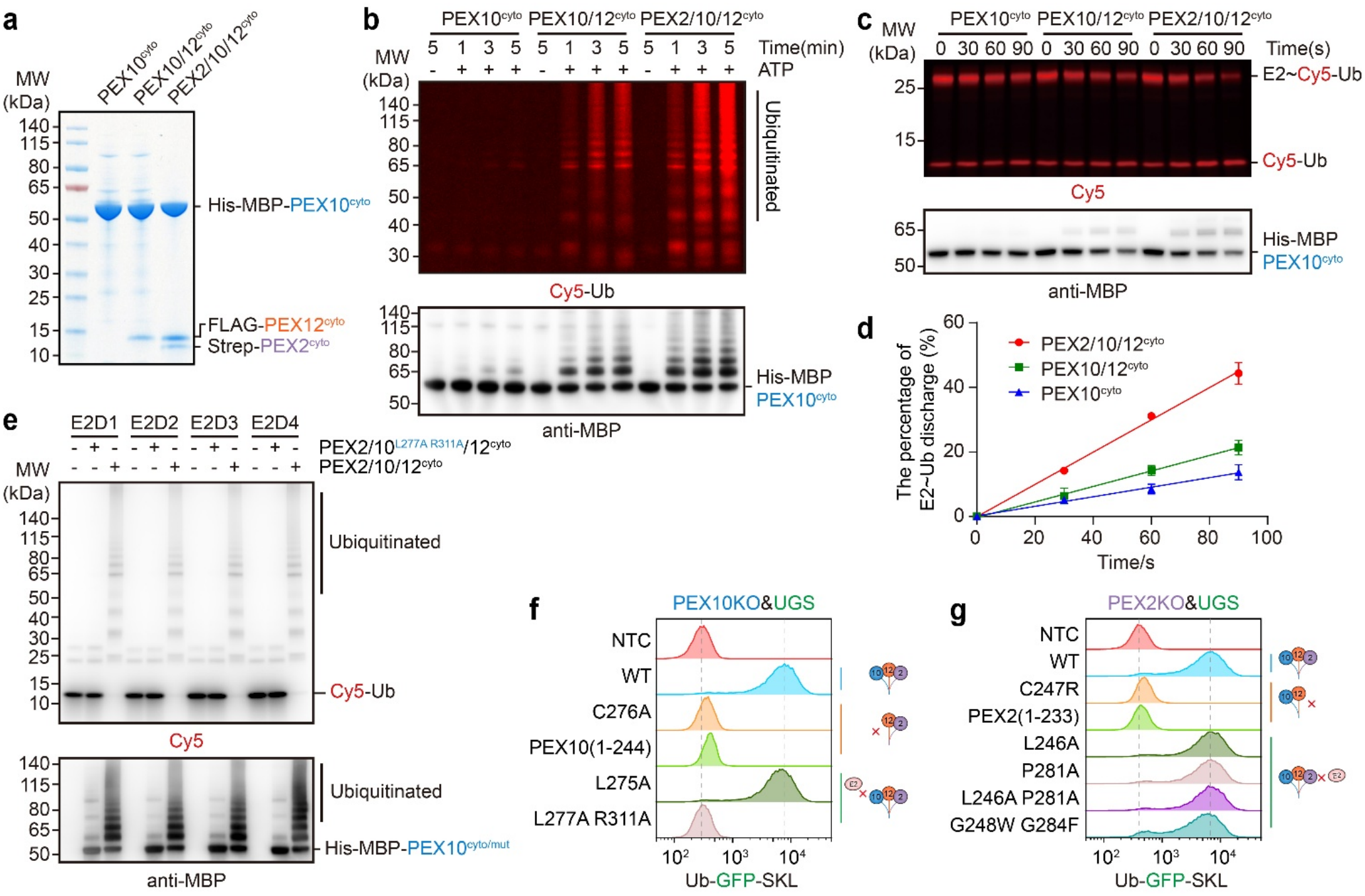
PEX10 RING E2 binding residures are essential for RING trimer ligase activity in vitro and peroxisomal protein import in cells. **(a)** Coomassie blue staining of monomeric(PEX10^cyto^), heterodimeric (PEX10/12^cyto^), and heterotrimeric (PEX2/10/12^cyto^) PEX complexes on SDS-PAGE. The protein states are indicated. **(b)** In vitro autoubiquitination assays of purified monomeric, heterodimeric, and heterotrimeric PEX RING constructs. Reactions were performed in the presence of E1, E2, Cy5-labeled ubiquitin (Cy5-Ub), and ATP for the indicated time periods. Upper panel, Cy5 fluorescence detection of ubiquitinated products. Lower panel, anti-MBP immunoblot analysis of the corresponding reactions. **(c)** E2∼Cy5-Ub discharge assays comparing monomeric PEX10^cyto^, heterodimeric PEX10/12^cyto^ or heterotrimeric PEX2/10/12^cyto^ complexes. UBE2D2 was preloaded with Cy5-Ub in the presence of E1 and ATP, followed by incubation with the indicated PEX complexes. The remaining E2∼Cy5-Ub thioester species were monitored at the indicated time points. Upper panel, Cy5 fluorescence detection. Lower panel, anti-MBP immunoblot analysis of the corresponding reactions. **(d)** Quantification of E2∼Ub discharge from the assays shown in (c). The percentage of E2∼Ub discharge was calculated based on the reduction in the remaining E2∼Cy5-Ub signal over time. Data are presented as mean ± SEM from three independent experiments (n = 3). **(e)** In vitro ubiquitination assays examining the activities of different UBE2D family members (E2D1–E2D4) in the presence of the wild-type PEX2/10/12^cyto^ complex or the indicated PEX10 mutant complex (L277A/R311A). Upper panel, Cy5 fluorescence detection of ubiquitinated products. Lower panel, anti-MBP immunoblot analysis of the corresponding reactions. **(f)** Flow cytometry histogram of Ub–GFP–SKL (UGS) in PEX10-knockout cells reconstituted with wild-type or mutant PEX10. Cartoons summarize construct features. **(g)** UGS distributions in PEX2-knockout cells reconstituted with wild-type or mutant PEX2. Cartoons summarize construct features.

The enhanced ligase activity of RING oligomers could result from either additional E2-interacting sites contributed by PEX12 and PEX2, or allosteric regulation of the PEX10 RING. To distinguish between these possibilities, we disrupted PEX10 E2-binding site with L277A and R311A mutation (**supplementary Fig. 3**). The RING trimer containing PEX10 L277A/R311A completely lost enzymatic activity with all four UBE2D family E2s tested (**Fig 3e**). Consistent with the loss of ubiquitin ligase activity in vitro, replacing wild type PEX10 with PEX10 L277A/R311A in cells abolished peroxisomal import (**Fig. 3f**), mirroring the effect of the RING truncated PEX10(1-244) and the catalytic inactive C276A mutant. We also mutated residues at putative E2 interacting sites of PEX2 (**supplementary Fig. 3**), L246A, P281A, G248W and G284F mutations caused no detectable peroxisomal import defect while deletion of the PEX2 RING domain abolished import (**Fig 3g**). These results suggest PEX10 enzymatic activity, mediated by E2 binding, is critical for peroxisomal import, whereas the PEX2 RING may play a structural rather than enzymatic role.

### The RING trimer pairs with various E2s via PEX10

In yeast, PEX2/10/12 partners with the ubiquitin-conjugating enzymes Pex4 and Ubc4 (a UBE2D homolog) to carry out ubiquitination, whereas human cells lack PEX4. To determine whether human E2s beyond the UBE2D family mediate peroxin-catalyzed ubiquitination, we purified 28 human E2s and tested each with the RING trimer for in vitro ubiquitination (**Fig. 4a**). In addition to the UBE2D family, UBE2E family members, UBE2W, and UBE2G2 demonstrated PEX2/10/12-dependent ubiquitination activity (**Fig. 4b**). To determine whether the activity of these newly characterized E2s also rely on PEX10 RING binding, we assessed self-ubiquitination with the RING trimer containing PEX10 L277A/R311A. These mutations abolished ubiquitination across all E2s tested, indicating that the PEX10 RING domain functions as the primary catalytic unit of the trimer regardless of the E2 applied (**Fig. 4c**). UBE2D and UBE2E family members share high similarity at the E2 core domain, but UBE2W is more divergent. To determine whether UBE2W contributes to peroxisomal import, we knocked it out in cells and observed no effect on peroxisomal protein import (**Fig. 4d, e**). Although it remains unclear which E2 enzymes predominate in PEX2/10/12-mediated ubiquitination in cells, these data confirm that E2-binding by the PEX10 RING is essential for peroxisomal protein import and human PEX10 RING can pair with various E2s.

**Figure 4.**
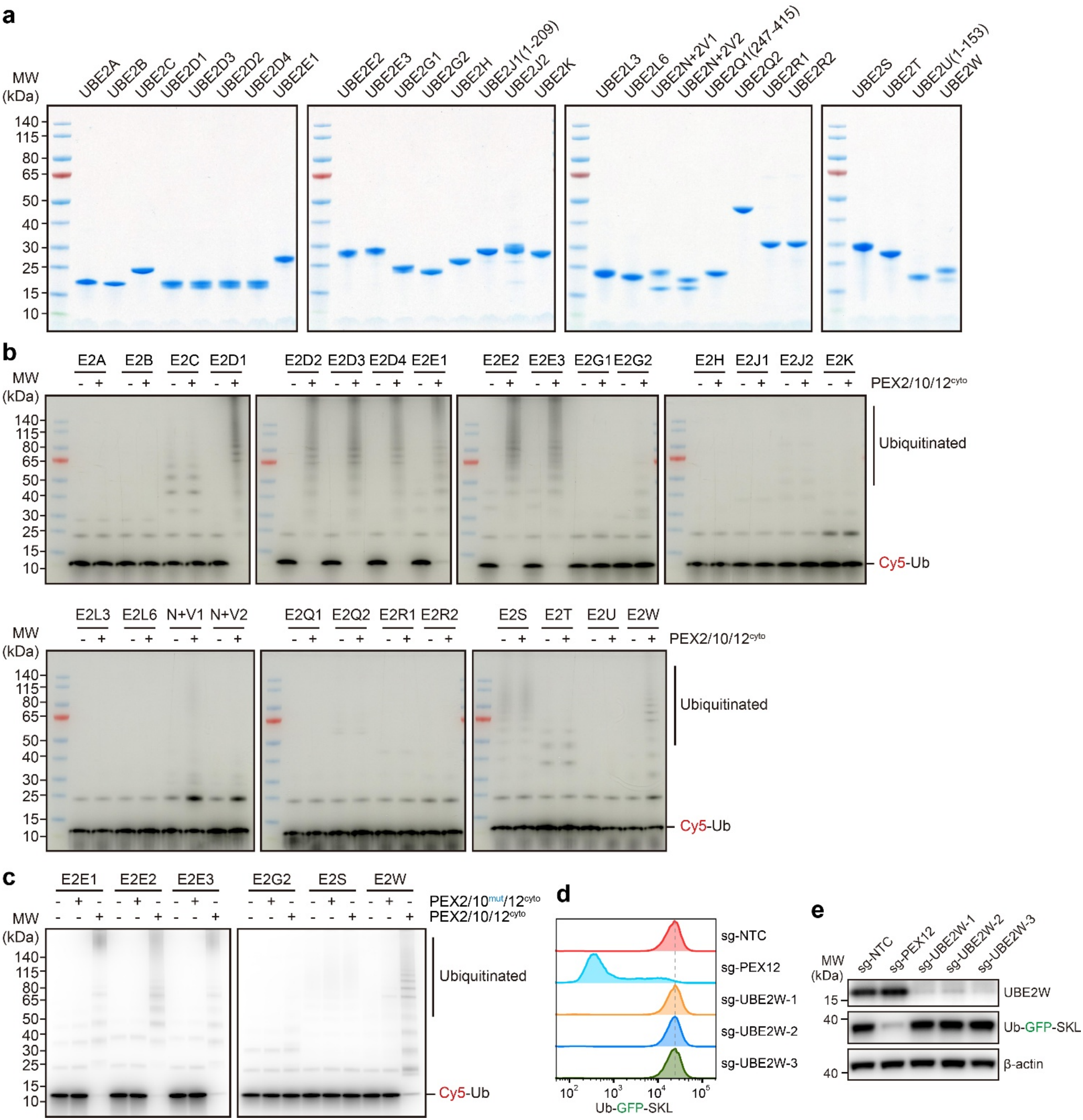
E2 screen identifies UBE2E family members to function with the RING trimer in PEX10-dependent manner. **(a)** Coomassie blue-stained SDS–PAGE gels of purified human E2 ubiquitin-conjugating enzymes used for the in vitro ubiquitination screen. The identities of the purified E2 enzymes are indicated above each lane. **(b)** Representative Cy5-labeled in vitro ubiquitination screen of purified human E2 enzymes in the presence or absence of the PEX2/10/12^cyto^ RING trimer. Reactions were performed for 30 min using E1, Cy5-labeled ubiquitin, ATP and the indicated E2 enzymes. Ubiquitinated products and free Cy5-labeled ubiquitin are indicated. **(c)** Analysis of the autoubiquitination activity of the PEX2/10/12^cyto^ complex in the presence of the indicated E2 enzymes. Ubiquitination assays were performed using either the wild-type PEX2/10/12^cyto^ complex or the PEX10 L277A/R311A mutant complex. Ubiquitinated products and free Cy5-labeled ubiquitin are indicated. **(d)** Representative flow cytometry histograms showing Ub-GFP-SKL fluorescence in HeLa cells transduced with sg-NTC, sg-PEX12 or three independent UBE2W-targeting sgRNAs. sg-PEX12 and sg-NTC served as positive and negative controls, respectively, for impaired peroxisomal protein import. NTC, non-targeting control. **(e)** Immunoblot analysis of UBE2W and Ub-GFP-SKL expression in the cell samples used for flow cytometry in (d), confirming UBE2W knockout and Ub-GFP-SKL expression. β-actin serves as a loading control.

### Structural model reveals a catalytically competent complex

To understand how the human RING trimer functions in the context of full-length membrane-embedded proteins, we generated a multi-component structural model using AlphaFold3^40^. This model included full-length PEX2/10/12, the ubiquitin-conjugating enzyme UBE2D2 loaded with ubiquitin, and the N-terminal region of the cargo receptor PEX5 (residues 1-33). Other members of UBE2D and UBE2E family members were also modeled without significant different outputs. We systematically modeled PEX5 fragments of different length, with PEX5(1-33) yielding the best interface predicted Template Modeling (ipTM) score. Remarkably, AlphaFold3 assembled all components into a coherent complex with high confidence scores (**supplementary Fig. 4a**).

In this configuration, the model agrees with our biochemical findings. First, the RING domains in prediction adopt the same trimeric architecture we observed in our crystal structure of the isolated cytosolic domains (**supplementary Fig. 4b**). Second, UBE2D2 is positioned to interact with PEX10 RING, with direct contacts with L277 and R311(**supplementary Fig. 4c**). Ubiquitin interacts with the activator PEX12 RING in a way similar to classic RING dimer/E2-Ub complexes (**supplementary Fig. 4d**).

The structural model reveals a potential catalytically intermediate complex. Strikingly, the C-terminal glycine of ubiquitin (Gly76) is positioned within 5 Å of both the E2 catalytic cysteine (Cys85) and the acceptor cysteine on PEX5 (Cys11) (**supplementary Fig. 4e**). This precise triangular alignment captures a snapshot of the catalytic intermediate during ubiquitin transfer from E2 to substrate, suggesting that even minor perturbations in RING geometry or PEX5 positioning would disrupt the reaction.

### Validation of the catalytically competent complex

To validate this catalytic intermediate model, we altered the restricted geometry of the RING domains and the position of ubiquitin acceptor cysteine on PEX5.

To release the geometry of RING trimer, we designed linker extension mutants (EX1, EX2, EX3) by inserting 4, 8, or 12 additional residues, respectively, between these domains (**Fig. 5a and supplementary Fig. 5a, b**). While direct detection of cellular PEX5 ubiquitination is technically challenging due to weak signals, we assessed function indirectly by measuring peroxisomal protein import. When expressed at comparable levels (**Fig. 5b**), the linker extension mutants exhibited import defects, as measured by Ub-GFP-SKL reporter fluorescence (**Fig. 5c, d**). The EX3 mutant, with the longest linker, showed the most severe reduction in GFP signal. Importantly, immunofluorescence staining of the peroxisomal membrane marker PMP70 confirmed normal peroxisome numbers across all conditions (**supplementary Fig. 5c, d**), demonstrating that reduced import reflects impaired catalytic function rather than organelle loss.

**Figure 5.**
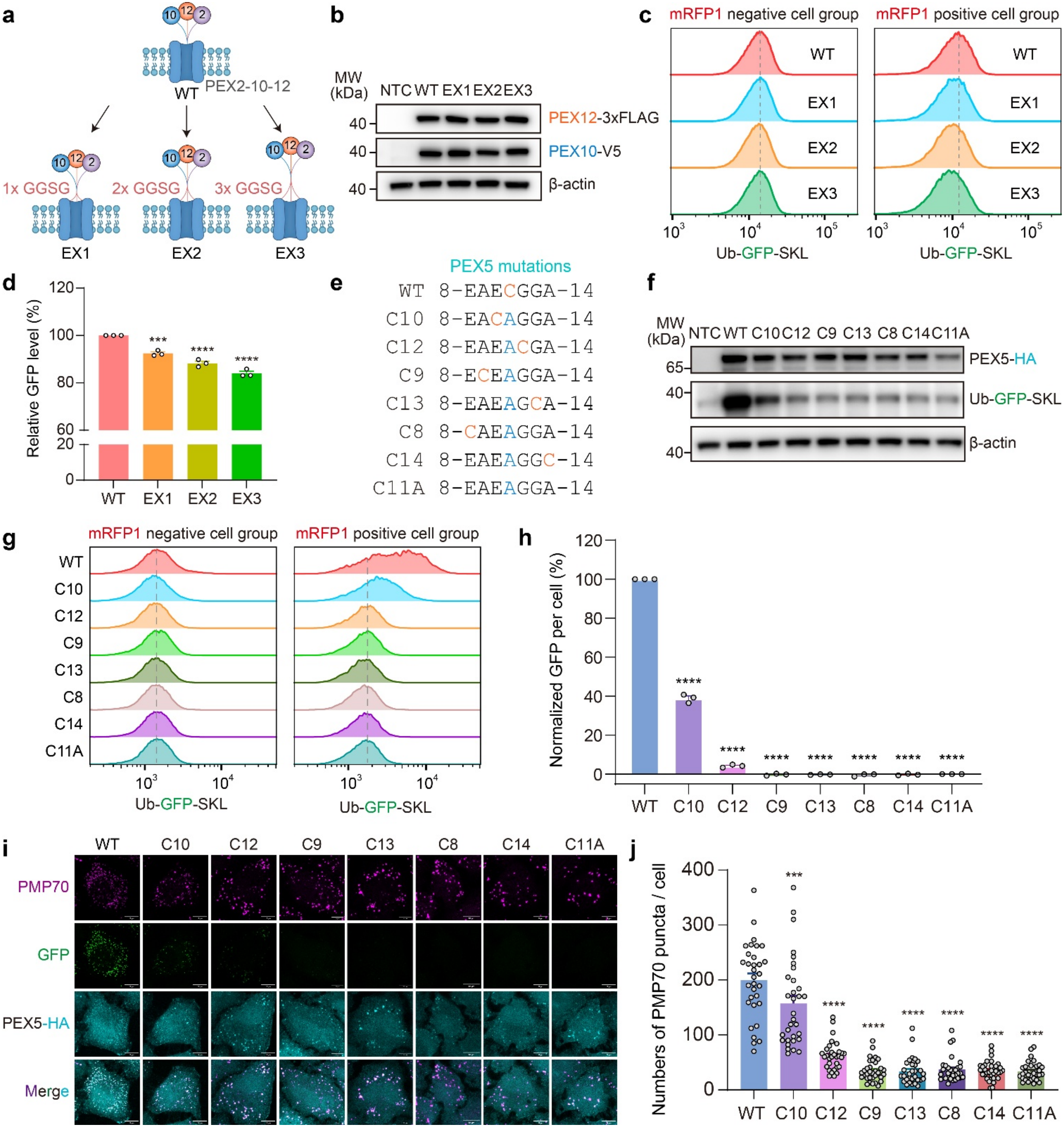
PEX2/10/12 ligase activity is sensitive to RING trimer geometry and substrate site. **(a)** Design of linker extension variants. Three extended linker variants (EX1–EX3) were generated by inserting one, two, or three Gly-Ser repeats between the RING domain and the TM region in each peroxin. WT, wild type. **(b)** Immunoblot showing the expression of PEX12-3×FLAG and PEX10-V5 in cells transfected with WT or linker variants (EX1–EX3). **(c)** Flow cytometry analysis of peroxisomal protein import. Cells expressing UGS were transfected with WT or linker variants. Ub-GFP-SKL fluorescence intensity were measured in mRFP1-negative (transfection negtive) and mRFP1-positive (transfection positive) cells. **(d)** Quantification of relative GFP levels. Mean GFP fluorescence intensity was measured in transfected cells in (c). Data are presented as mean ± SEM (n = 3 biological replicates). Statistical significance was determined by one-way ANOVA with Dunnett’s tests compared to WT-expressing cells (***p = 0.0002; ****p < 0.0001). **(e)** Sequences of the wild-type and mutant PEX5 N-terminal segment (residues 8–14). **(f)** Immunoblot analysis of PEX5-HA, Ub-GFP-SKL in cells expressing WT or PEX5 variants in PEX5-knockout HeLa cells. **(g)** Flow cytometry analysis of peroxisomal protein import. Histogram plots of Ub-GFP-SKL in cells expressing WT or PEX5 variants, with mRFP1 as a transfection marker. **(h)** Quantification of normalized mean GFP levels. Data are derived from three independent biological replicates and shown as mean ± SEM. Statistical significance was determined by one-way ANOVA with Dunnett’s tests compared to WT-expressing cells (****p < 0.0001). **(i)** Confocal fluorescence microscopy of cells transfected with PEX5 WT or mutant variants. Images show peroxisomes (PMP70, magenta), peroxisomal matrix protein (Ub-GFP-SKL, green), and PEX5-HA (cyan). Scale bar, 10 μm. **(j)** Quantification of PMP70 puncta numbers in (e). From left to right, sample sizes (number of cells) were 32, 32, 31,33,30,30,35 and 30. Data are shown as mean ± SEM. Statistical significance was determined using one-way ANOVA with Dunnett’s tests compared to WT-expressing cells (***p = 0.0004; ****p < 0.0001). Experiments were repeated independently three times with similar results.

To alter the position of ubiquitin acceptor cysteine, we systematically relocated Cys11 to adjacent positions on PEX5, shifting by single amino acid while mutating the original Cys11 to alanine (**Fig. 5e**). We expressed these PEX5 variants with miniCMV for low level expression in PEX5 knockout cells and assessed their ability to rescue peroxisomal import (**Fig. 5f**). Wild-type PEX5 fully reconstituted import function, and the Cys10 variant partially rescued import, while all other variants failed to restore function (**Fig. 5g, h**). Consistent with the established coupling between peroxisomal import and peroxisome homeostasis^11^, only cells expressing wild-type or Cys10 PEX5 maintained stable peroxisome populations (**Fig. 5i, j**).

Taken together, these results support the predicted structural model of the catalytic intermediate, and suggest that precise geometric alignment of the RING trimer and the Cys position is essential for productive PEX5 ubiquitination and recycling, and thus the peroxisomal protein import.

### The overall architecture of human PEX2/10/12 complex

The structural and biochemical dissection of PEX RING trimer aligns well with disease-causing mutations identified in patients with peroxisome biogenesis disorders. We mapped known pathogenic mutations onto each RING domain (**Fig. 6a**)^26–28,41,42^ and tested their effects on peroxisomal import. All tested PEX10 mutations showed defective import (**Fig. 6b**). PEX10 L277 and R311 are located on the E2-binding surface, while C276, C296, and H290 are required for RING folding through zinc coordination. In contrast, no surface mutations in PEX2 have been associated with disease, only deletions or folding mutations are pathogenic, supporting the idea that PEX2 RING contributes structurally rather than catalytically. Consistent with PEX12 RING’s role as an enzymatic activator^23,36,43^, mutations in PEX12 impaired peroxisomal import, likely by reducing PEX10 activity (**Fig. 6c**).

**Figure 6.**
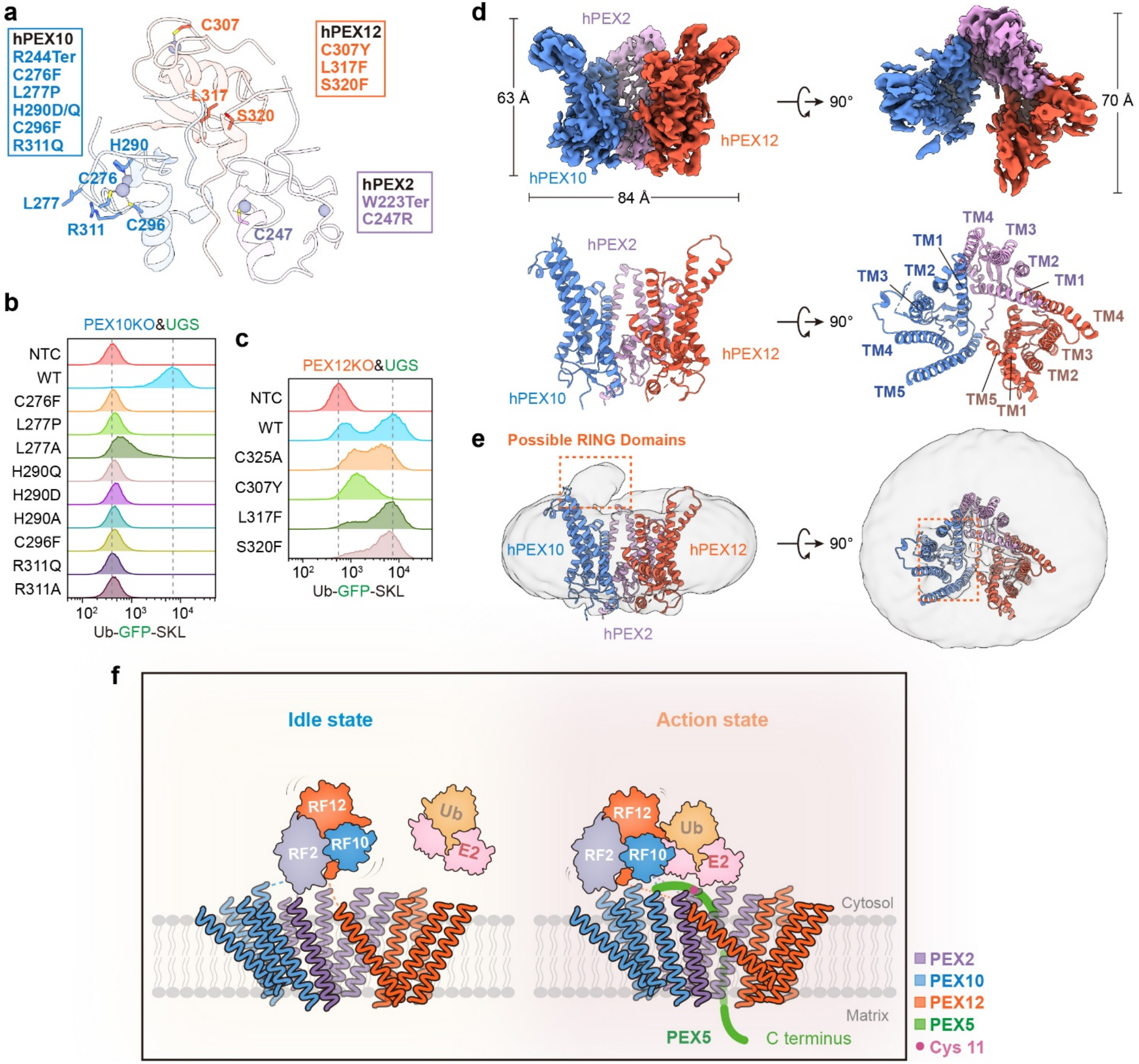
Disease-related mutation analysis of the human PEX2/10/12 complex and a model for PEX5 ubiquitination. **(a)** Mapping of reported variants associated with peroxisome biogenesis disorders onto the crystal structure of the PEX2/10/12^cyto^ complex. Variant labels are colored by subunit (PEX10, blue; PEX12, orange; PEX2, purple). Grey spheres represent zinc ions. **(b)** UGS distributions in PEX10-knockout cells reconstituted with PEX10 patient variants from (a). **(c)** UGS distributions in PEX12-knockout cells reconstituted with PEX12 patient variants from (a). **(d)** Cryo-EM density map and corresponding atomic model of the human PEX2/10/12 complex, shown in side and cytosolic views. PEX2, PEX10 and PEX12 are colored plum, cornflower blue and tomato, respectively. Transmembrane helices are labeled, and the overall dimensions of the complex are indicated. **(e)** Model of the PEX2/PEX10/PEX12 complex fitted into a low-resolution EM density map, shown from two orthogonal views. The color stain and view are consistent with (d). Boxes highlight the possible density of the RING trimer. **(f)** The working model for the RING trimer-mediated site-specific mono-ubiquitination on PEX5. Idle state (left): The cytosolic RING trimer of PEX2, PEX10 and PEX12 (RF2, RF10 and RF12) are linked to their respective TM5 helices by flexible tethers and execute limited motions on the cytosolic face with E2 binding surface buried. Action state (right): RF10 captures a ubiquitin-loaded E2 to orient it to the acceptor Cys11 of PEX5 for thio-ester transfer.

It’s challenge to capture catalytic intermediate for structure determination, we sought to determine the cryo-EM structure of the full-length human PEX2/10/12 complex to gain insight of the domain arrangement. Each PEX protein contains five transmembrane (TM) helices, with the RING domain tethered to TM5. The density map resolved TM helices 1-4 in hPEX2 and hPEX12, partial TM5 in hPEX12, and TM 1-5 in hPEX10 (**Fig. 6d and supplementary Fig 6**), but not the RING domains. We aligned the transmembrane (TM) regions of hPEX2/10/12 to the full-length TtPEX2/10/12 structure (**supplementary Fig 7**). Individual TM domains align well between species, with RMSD values of 0.89–1.13 Å (**supplementary Fig 7a**). The overall TM packings are similar (**supplementary Fig 7b**), suggesting a conserved substrate-binding channel in both species. We can observe some residual electron density extending from the transmembrane region near the exit gate of the hPEX2/10/12 channel (**Fig. 6e**). However, the resolution is insufficient to confidently fit the RING trimer structure into the map. This suggests that in the idle state, the RING domains may adopt multiple confirmations.

Giving the flexibility of RING trimer in the free PEX2/10/12 complex and the rigidity requirement for the catalytic intermediate, we propose the following working model for human PEX2/10/12 ubiquitin ligase (**Fig. 6f**). The complex exists as a bipartite trimer with both transmembrane and cytosolic RING regions assembled in 1:1:1 stoichiometry. The relatively flexible linkers connecting TM region and the RING domains permit lateral repositioning of the RING trimer while restricting its rotational freedom. This constrained mobility ensures that the E2-binding interface on PEX10 can only orient the ubiquitin-loaded E2 toward Cys11 on PEX5, enforcing site specificity for ubiquitination.

## DISCUSSION

### Potential role of PEX2 RING

In our model, the hPEX10 RING domain is the primary catalytic unit that recruits E2 for site-specific ubiquitination of PEX5, while hPEX12 acts as a co-activator in vitro. We found hPEX2 plays a structural role. Giving the precision required for site-specific ubiquitination and the three RINGs form a trimer, we propose that hPEX2 RING tethers hPEX10/12 on the exit of the translocon channel to limit the otherwise broadly-active hPEX10/12 activity. PEX10/12 demonstrated strong ubiquitination activity in vitro, with no site specificity in self-ubiquitination. PEX10/12 RING dimer would wobble without the third tether to the transmembrane region. In the presence of PEX2 RING, the triangular structure will limit the orientation of the catalytic PEX10 RING, forcing the bound E2∼ub to face to the translocon channel. Therefore, in the context of the full-length protein, the ubiquitination towards unrelated lysines would be limited. Consistent with this model, full-length hPEX2/10/12 is much less active in vitro than the isolated RING trimer (**Supplementary Fig. 8a**). The relatively rigid orientation between the transmembrane region and the RING trimer restricts access to other lysines, supporting an inhibitory role for the PEX2 RING in limiting nonspecific ubiquitination. However, we cannot exclude the possibility that PEX2 RING may have other structure functions, such as binding to other proteins necessary for peroxisomal protein import. Overall, we propose that PEX10 serves as the primary catalytic RING that engages the E2 enzyme, while PEX2 functions to constrain the geometry of the complex to enforce site-specific modification at Cys11 of PEX5.

Ubiquitin ligases were genetically predicted through the presence of RING domains or other characteristic ligase domains. However, some RING proteins are pseudo-ligases that lack ubiquitin ligase activity, and their function remains unclear. Previous studies suggest that certain pseudo-RINGs may serve as activating partners for catalytic RING proteins, with PEX12 RING appearing to be an example. Here we suggest PEX2 RING as the inhibitory RING domain that binds the catalytic RING (PEX10) and restricts its orientation, and thereby achieving substrate specificity. This study provides new insights into RING domain function.

### Comparison of PEX2/10/12 function in human and yeast

Early studies suggest that human and yeast PEX2/10/12 ligases use different catalytic mechanisms. In *S. cerevisiae*, it has been shown that each of the RING domains is catalytically active, while the formation of heterodimeric RING complexes activates the auto-ubiquitination^31^. It was proposed that different RING heterodimers pair with different E2s to execute different types of ubiquitination. Pex10/2 pairs with Ubc4p for poly-ubiquitination, while Pex10/12 pairs with Pex4 for Pex5 mono-ubiquitination^22^. ScPex10 catalytic activity seem to be redundant for peroxisomal protein import since the mutations of ScPex10 E2-binding site can fully rescue peroxisome defect in Pex10-deficient cells^30^. An alternative model suggests ScPex2 alone mediates the mono-ubiquitination of Pex5 for peroxisomal import^23^. The understanding of ScPex2/10/12 function is still controversial, given that multiple E2s are involved.

On the other hand, human genome encodes no Pex4 homolog, raising the question of whether alternative E2 enzymes compensate for the absence of Pex4. Previously, nine human ubiquitin conjugating enzymes were screened against individual RINGs to identify the optimal E2 for each RING^17^. However, isolated RINGs may not reflect their function in intact complexes, and the screen covered only a subset of human E2s. In this study, we systematically screened 28 human E2s with the RING trimer complex and found no dedicated E2s for peroxisomal import. Several UBE2D and UBE2E family members function with the RING trimer in a PEX10 dependent manner. Given the high similarity between these E2s, hPEX2/10/12 may use redundant E2s to carry out PEX5 ubiquitination.

Previous studies of hPEX2/10/12 suggest the three RINGs are indispensable for peroxisomal protein import, similar to ScPex2/10/12. However, the exact role of each RING is not clear. It was shown that hPEX10 RING has ligase activity in vitro with UBE2D2, and the presence of hPEX12 activates hPEX10 RING^17^. Disease-associated PEX10 mutations were reintroduced into patient-derived PEX10-deficient fibroblasts, but none rescued peroxisomal import^17^. The PEX10 mutants previously examined, C273A, H290Q and C310G, affect residues involved in Zn^2+^ incorporation into the RING domain. These mutations not only abolish RING catalytic activity, but also disrupt its overall structure. Therefore, it remains unclear whether hPEX10 contributes catalytically or structurally. In this study, we mutated hPEX10 RING surface residues to disrupt its E2 binding while maintaining its overall structure. Although similar mutations of ScPex10 have no effect on peroxisomal import, hPEX10 mutants failed to import peroxisomal proteins. These results suggest hPEX10 is the primary catalytic unit and that human and yeast have evolved distinct strategies for PEX5 site-specific ubiquitination.

Based on prior studies and our findings, the key difference is that ScPex10 catalytic activity is dispensable for peroxisomal import, since ScPex4 uniquely functions with other RINGs in yeast, whereas hPEX10 catalytic activity is essential for peroxisomal protein import in human cells. Indeed, hPEX10 is the only catalytic unit that works with all the tested human E2s. Understanding this difference is important for developing therapies to restore PEX ligase function in patients.

### Limitation of this study

One major limitation is that the in vitro ubiquitination assay relied on self-ubiquitination rather than the real substrate PEX5. Although adding purified PEX5 to the assay does produce its ubiquitination, we do not believe this reflects the site-specific ubiquitination of PEX5 at the membrane, for the following reasons. As previously reported^23,44^, the N-terminus of PEX5 must be threaded into the retro-translocon channel to be ubiquitinated. This assembly does not occur spontaneously, it requires Pex8 in yeast and perhaps other unknown factors in human cells. Consequently, in vitro studies observed lysine-directed ubiquitin ladders on PEX5 rather than mono-ubiquitination on cysteine^17^, a result we also reproduced (**supplementary Fig. 8b**). Because this may not reflect the true function of hPEX2/10/12 on the membrane, we used an auto-ubiquitination assay to assess intrinsic enzymatic activity in vitro and relied on the peroxisomal import assay as the final readout of functional hPEX2/10/12 in cells. Nevertheless, in vitro ubiquitination efficiency of hPEX10 RING aligns with cellular peroxisomal import efficiency, supporting the proposed working model.

### Experimental model and study participant details

#### Cell culture and reagents

HEK293T (CRL-1573; ATCC) and HeLa (CCL-2; ATCC) cells were cultured in Dulbecco’s Modified Eagle’s Medium (DMEM) supplemented with 10% Fetal Bovine Serum (FBS) and antibiotics (100 U/mL penicillin and 100 µg/mL streptomycin) at 37°C with 5% CO₂. All cells were tested for mycoplasma contamination and found negative.

## METHOD DETAILS

### Molecular cloning

To generate the co-expression plasmids for human PEX2/10/12 cytosolic regions, PEX2 (GenBank accession no. NP_000309.2 residue 234-305), PEX10 (GenBank accession no. NP_002608.1 residue 243-326), PEX12 (GenBank accession no. NP_000277.1 residue 277-359) were amplified individually by PCR from the cDNA. These sequences were incorporated into the first multi-clone site in pRSFDuet vector (#71341;Sigma-Aldrich) via Gibson assembly and expressed under T7 promoter control. PEX10 is fused to an N-terminal His-MBP tag with a TEV protease cleavage site, while PEX2 and PEX12 contain N-terminal Strep-tag II and FLAG tag, respectively, each followed by a HRV-3C protease cleavage site. Ribosome-binding site (RBS) were inserted between the three genes to enable polycistronic expression.

The full-length cDNA of human PEX2/PEX10/PEX12, linked by self-cleaving peptide T2A and P2A, was cloned into pEG-BacMam^45^ with a C-terminal monomeric enhanced green fluorescent protein (mEGFP) followed by a Strep tag (WSHPQFEK) and a 3C protease site (LEVLFQ/GP) inserted between PEX2 and mEGFP.

For mammalian expression, we used the pHR_EF1a (modified from pHR_PGK, #79120; Addgene) for lentiviral packaging. Human PEX2, PEX10, PEX12 and their mutants were cloned into pHR_EF1a using Gibson assembly. PEX12 carries a C-terminal 3xFLAG tag, PEX10 has a C-terminal V5 tag, and PEX2 is fused to C-terminal mRFP1, with each separated by a 2A peptide. For RING domain extension experiment, we introduced 1×, 2×, or 3× GGSG linkers after residue Ala278 of PEX12, residue Ala266 of PEX10, and residue Leu227 of PEX2.

For PEX5 positional-shift experiment, human PEX5 (GenBank accession no. NP_000310.2) was cloned into a modified pMiniCMV vector containing a C-terminal HA tag, followed by an mRFP1 cassette separated by an internal ribosome entry site (IRES) to enable co-expression. The pMiniCMV vector was derived from pcDNA3.1/myc-His B (#V80020; Invitrogen) by removal of 564 bp upstream of the CMV promoter^11^. All PEX5 variants were generated by site-directed mutagenesis or overlap-extension PCR.

For E2 enzyme purification, most E2 proteins were tagged with an N-terminal 6×His tag and subcloned into the pRSFDuet vector. In contrast, UBE2N, UBE2V1, and UBE2V2 were fused with an N-terminal GST tag and subcloned into the pGEX-6P-1 vector. A PreScission protease (3C) cleavage site was introduced between the GST tag and the E2 enzymes.

### Protein expression and purification

hPEX2/10/12^cyto^ protein (Fig. 1b) was expressed in *Escherichia coli* BL21(DE3) cells. The cells were transformed and grown in LB medium at 37 °C under 50 µg/ml kanamycin selection until reaching an OD_600_ of 0.6–0.8. Protein expression was induced overnight with 0.2 mM Isopropyl β-D-1-thiogalactopyranoside (IPTG) at 16 °C. The cells were harvested by centrifugation at 4000g for 15 minutes at 4 °C. The pellet was resuspended in lysis buffer (50 mM Tris-HCl, pH 8.0, 200 mM NaCl, 1 mM PMSF) and lysed using a high-pressure homogenizer. The lysate was clarified by centrifugation at 35,000g for 1 hour. The supernatant was applied to Ni-NTA resin (L00666,GenScript), washed with 10 column volumes of lysis buffer containing 30 mM imidazole, and eluted with 5 column volumes of lysis buffer containing 250 mM imidazole. The eluate was incubated with 1:100 (v/v) TEV protease at 4 °C overnight to remove the His-MBP tag. After confirming the completion of TEV digestion by SDS-PAGE and Coomassie Brilliant Blue (CBB) staining, the digest was applied to Strep-Tactin^®^XT 4Flow (2-5010-025,IBA), washed with 10 column volumes of Buffer W (100 mM Tris, pH 8.0, 150 mM NaCl), and eluted with 3 column volumes of Buffer W containing 50 mM biotin. The eluate was incubated with 1:300 (v/v) GST-tagged HRV-3C protease at 4 °C overnight to remove the Strep tag. The protein solution was concentrated with a 10-kDa cut-off Amicon filter (Merck/Millipore) and loaded onto a Superdex 200 Increase 10/300 GL column (Cytiva) equilibrated with buffer (20 mM HEPES, pH 7.3, 150 mM NaCl). Peak fractions were collected and stored at -80 °C. For proteins with tags required for static light scattering, the two-step enzymatic cleavage was omitted, and a two-step tandem purification was performed directly.

For ubiquitination assays, monomeric, heterodimeric, and heterotrimeric RING constructs comprising the cytosolic domains of hPEX2, hPEX10, and hPEX12 were prepared. The heterotrimeric hPEX2/10/12^cyto^ complex was expressed and purified as described above, and the monomeric and heterodimeric constructs were prepared under the same conditions. Briefly, all constructs were cloned into a modified pRSFDuet vector carrying an N-terminal His-MBP tag and overexpressed in BL21(DE3) cells. Cultures were grown in LB medium at 37 °C to an OD₆₀₀ of 0.6–0.8, and protein expression was induced with 0.2 mM IPTG at 16 °C for 16–18 h. After cell lysis, the proteins were purified using the same Ni-NTA affinity chromatography protocol and buffers as the heterotrimeric complex, followed by size-exclusion chromatography on a Superdex 200 Increase 10/300 GL column (Cytiva). The peak fractions corresponding to the monomers, heterodimers were collected, flash-frozen in liquid nitrogen, and stored at −80 °C until use.

PEX2/PEX10/PEX12 complex was overexpressed in HEK293F cells maintained in SMM 293-TII medium supplemented with 1% fetal bovine serum (FBS) at 37 °C under 8% CO_2_. For transfection, 0.8 mg plasmid was mixed with 3.2 mg polyethylenimine (PEI) for 15 min incubation and was then added to 800 mL HEK293F cells at a density of 2.5 × 10⁶ cells/mL. After 8 h culture at 37°C, 10 mM sodium butyrate was added, and the cells were harvested after an additional 48 h culture at 30°C. The cells were resuspended in lysis buffer containing 20 mM Tris-HCl pH 8.0, 150 mM NaCl, 1% lauryl maltose neopentyl glycol (LMNG), 0.2% cholesteryl hemisuccinate (CHS) and protease inhibitor cocktails (0.8 μM aprotinin, 2 μg/ml leupeptin, 2 μM pepstatin A and 1 mM PMSF). After lysis for 2 h at 4°C, the cell debris was removed by centrifugation at 50,000 ×g for 1 hour. The supernatant was filtered through a 0.45 μm filter and incubated with Strep-Tactin resin for 1 h at 4 °C. The resin was washed with wash buffer containing 20 mM Tris-HCl pH 8.0, 150 mM NaCl, 0.01% glyco-diosgenin (GDN). The PEX2/PEX10/PEX12 complex was eluted with wash buffer supplemented with 5 mM desthiobiotin and subsequently concentrated to under 1 mL using a 100 kDa molecular weight cutoff concentrator. The complex was cleaved with HRV 3C protease on ice for 1 h to remove the C-terminal tag on PEX2, and subsequently loaded onto Superose 6 Increase 10/300 GL column pre-equilibrated in 20 mM Tris-HCl pH 8.0,150 mM NaCl and 0.01% GDN. Peak fractions were collected and concentrated to 7.7 mg/mL for cryo-EM sample preparation.

For E2 purification, human E2 ubiquitin-conjugating enzymes were recombinantly expressed in *Escherichia coli*. Unless otherwise stated, E2s were expressed as N-terminal 6×His-tagged proteins in *E. coli* BL21(DE3) cells. Cultures were grown in LB medium at 37 °C to an OD_600_ of 0.6–0.8, induced with 0.2 mM IPTG and incubated at 16 °C overnight. Cell pellets were resuspended in lysis buffer containing 50 mM Tris-HCl, pH 8.0, 200 mM NaCl and 1 mM PMSF, and lysed by high-pressure homogenization. After clarification by centrifugation, the lysate was loaded onto Ni-NTA resin. The resin was washed with buffer containing 30 mM imidazole, and bound proteins were eluted with buffer containing 250 mM imidazole. Proteins were further purified by size-exclusion chromatography on a Superdex 200 Increase 10/300 GL column (Cytiva), equilibrated in 20 mM HEPES, pH 7.3, and 150 mM NaCl. Ube2N, Ube2V1 and Ube2V2 were expressed as N-terminal GST-fusion proteins and purified using Glutathione Resin (GenScript). After washing, the GST tags were cleaved on-column with HRV 3C protease at 4 °C overnight. The flow-through containing untagged proteins was collected and further purified by size-exclusion chromatography under the same buffer conditions.

### Crystallization, data collection, and structure determination

Crystallization of the hPEX2/10/12^cyto^ complex was obtained using the hanging drop vapor diffusion method by mixing equal volumes of the protein solution (5.7 mg/ml) and the reservoir solution (0.1 M sodium citrate tribasic dihydrate pH 5.5, 16% w/v polyethylene glycol 8,000) at 20 °C. The crystals were cryoprotected with the reservoir solution supplemented with 30% (v/v) glycerol and flash-cooled in liquid N_2_. Diffraction data were collected at BL18U of National Facility for Protein Science Shanghai, and processed with HKL3000^46^. The statistics of the diffraction data are summarized in **Supplementary Table 1.**

The crystal structure of the hPEX2/10/12^cyto^ complex was solved by the molecular replacement (MR) method implemented in Phenix^47^. The RING domains from *Thermothelomyces thermophilus* Pex2/10/12 (PDB code 7T92) structure were extracted and all the residues were replaces with Ala to be used as the search model. Model building was performed with Coot^48^ and structure refinement was carried out using Phenix^47^. The structure figures were generated using ChimeraX^49^. The statistics of the structure refinement and the quality of the final structure models are also summarized in **Supplementary Table 1**.

### Cryo-EM sample preparation and data collection

For cryo-EM analysis, 4 μL of purified protein was deposited onto glow-discharged Quantifoil holey carbon grid (Quantifoil Cu R 2/1, 200 mesh). Following the sample application, the grid was blotted for 3 s with a blot force of 0 at 8 °C and 95% humidity, then plunge-frozen into liquid ethane cooled by liquid nitrogen using a Vitrobot. Cryo-EM data were acquired on a 300 kV FEI Titan Krios microscope equipped with an energy filter and a Gatan K3 direct electron detector. Movies were automatically collected in super-resolution mode using EPU software, with a calibrated pixel size of 0.5275 Å, a dose rate of ∼20 e⁻/pixel/s, a total dose of 48 e⁻/Å², and a defocus range of -1.0 to -2.0 μm.

### Cryo-EM data processing

All data were processed in CryoSPARC (v4.6.0)^50^. A total of 6,988 movies were collected and subjected to motion correction and CTF estimation. Micrographs with CTF estimation better than 5 Å were retained. Particle selection was initially performed using blob picking, followed by multiple rounds of 2D classification to generate high-quality 2D classes for use as templates in template-based and Topaz picking. Particles from each methods were extracted with a binning factor of 4, independently subjected to two rounds of 2D classification, and the resulting high-quality particles were merged and deduplicated, yielding a final dataset of 2,533,063 particles. The remaining particles were re-extracted with a binning factor of 2 and subjected to multi-round ab-initio reconstructions and 3D refinement, resulting in a well-defined initial volume. This volume was then used as a good reference for heterogeneous refinement with bin2 particles, leaving 438,495 particles. Particles were then re-extracted with bin1 and subjected to non-uniform refinement and local refinement, yielding a final map at an overall resolution of 3.65 Å. In this map, the RING domain is visible only at low contour levels and poorly resolved. The first four TM helices (TM1-TM4) of each subunit are well resolved with clear side chains. For TM5 which links the RING domain in each subunit, only TM5 of PEX10 was almost completely resolved, yet still with a lower resolution compared to other TM helices. To improve local resolution, we performed local 3D classification with a transmembrane domain mask, which initially improved TM5 density for PEX10, but further refinement did not enhance it. We further tested local refinement by applying different masks on the transmembrane domains of PEX2, PEX10, and PEX12. When masking PEX2 and PEX12, the refinement reached 3.54 Å, whereas masking PEX10 and PEX12 yielded a similar resolution of 3.52 Å. In contrast, excluding PEX12 and applying a focused mask on PEX2 and PEX10 further improved the resolution to 3.31 Å. However, none of these trials succeeded in improving the densities for TM5 of each subunit. These results also indicate that PEX12 exhibits the greatest conformational variability among the three subunits, which might limit the final resolution. We therefore used the map from initial local refinement at an overall resolution of 3.65 Å for subsequent structural analysis.

### Cryo-EM model building and validation

The initial PEX2/10/12 structural model was predicted by AlphaFold2 and fitted into the cryo-EM density map using ChimeraX^51^. Manual model adjustment and rebuilding were performed in Coot^48^. Owing to the limited resolution, residues 190-305 of PEX2, 124-138 and 254-326 of PEX10, and 1-14, 218-233, and 260-359 of PEX12 were excluded from the final model. The final models were refined in real space with PHENIX^47^, and local resolution was estimated in CryoSPARC (v4.6.0)^50^. The statistics for structure refinement and the quality assessment of the final structural models are summarized in **Supplementary Table 2**.

### Determination of molecular weight by static light scattering

To measure the molecular weight of the hPEX2/10/12^cyto^ protein complex, we employed static light scattering (SLS) coupled to size-exclusion chromatography (SEC). Protein samples were first separated on a Superdex 200 Increase 10/300 GL column (Cytiva) equilibrated with HEPES buffer (20 mM HEPES pH 7.3, 150 mM NaCl) at room temperature. The SEC system was connected to a multi-angle light scattering (MALS) detector (DAWN HELEOS, Wyatt Technology) and a refractive index (RI) detector. The flow rate was maintained at 0.5 mL/min, and 50 µL of protein solution at a concentration of 7-9 mg/mL was injected for analysis. The MALS detector measured the intensity of light scattered by the protein complex at 18 different angles, allowing the calculation of the molecular weight using the Rayleigh equation. The weight-average molecular weight (Mw) was determined directly from the scattered light intensity, while the RI detector provided concentration data.

### Cell transfection and lentiviral packaging

Cells were transiently transfected with substrate plasmids using polyethylenimine (PEI) or FuGENE HD transfection reagent (E2311, Promega). The transfection mixture was prepared according to the manufacturer’s protocol and added to cells at 60-80% confluency.

For lentivirus production, HEK293T cells were seeded in 10 cm plates and grown to 60-70% confluency. Cells were co-transfected with 12 ug lentiviral transfer plasmid, 7.2 ug of the packaging plasmid (pCMV-dR8.1), and 4.8 ug of the envelope plasmid (pCMV-VSV-G) using the PEI lipofection method. After 8 hours, the transfection medium was replaced with 12 ml fresh DMEM containing 10% FBS. Supernatants containing lentiviral particles were collected at 48 hours post-transfection, filtered through a 0.22 µm PVDF filter. The filtered viral supernatant was rapidly frozen in liquid nitrogen and stored at -80°C until use.

### Construction of PEX5 knockout cell line

The PEX5 knockout cell line was generated by transient transfection of a plasmid derived from the Zhang Lab^52^ co-expressing SpCas9, sgRNA (5′-TAGCCATCAGTGCATTGCGG-3′), and GFP. The sgRNA was selected from a published human genome-wide CRISPR library^53^ targeting exon12 of PEX5. HeLa cells were transiently transfected, and GFP-positive cells were sorted via fluorescence-activated cell sorting (FACS) at 48 hours post-transfection into 96-well plates for monoclonal expansion. Biallelic mutations were validated by genomic PCR amplification of the target locus followed by Sanger sequencing and Western blot.

### Stable expression of UB-GFP-SKL via lentiviral transduction in PEX5-knockout HeLa cells

The expression of UB-GFP-SKL was driven by the EF1α promoter, and the lentiviral packaging procedure was performed as previously described. At 48 hours post-lentiviral infection of the PEX5-knockout HeLa cell line, cells were randomly sorted into 96-well plates for monoclonal expansion. To prevent proteasomal degradation of UB-GFP-SKL, cells were treated with 50 nM Bortezomib for 24 hours prior to Western blot analysis. Clones with stable UB-GFP-SKL expression were identified using an anti-GFP antibody.

### Generation of PEX2-, PEX10- and PEX12-knockout UGS reporter cell lines

A HeLa cell line that stably expresses the peroxisomal matrix–import reporter Ub-GFP-SKL (UGS) was used as the parental background. CRISPR-Cas9-mediated knock-out (KO) of PEX2, PEX10 or PEX12 was carried out with a single-vector plasmid that co-expresses SpCas9, sgRNA and mCherry. Oligonucleotides encoding the sgRNA protospacers were cloned into the BbsI site of the vector: PEX2:5′-TGGCTGATATCTCAGGTTAG-3′; PEX10:5′-TCATCCAGGTGGACCCATCG-3′; PEX12: 5′-GGCCATGTTCACAAATGGGT-3′, UGS cells were transiently transfected, and mCherry-positive cells were sorted via fluorescence-activated cell sorting (FACS) at 48 hours post-transfection into 96-well plates for monoclonal expansion. Biallelic mutations were validated by genomic PCR amplification of the target locus followed by Sanger sequencing.

### Flow cytometry

All cells used for flow cytometry analysis expressed exogenous fluorescent proteins and were not subjected to immunostaining. After 48 hours of lentiviral infection with different hPEX2/10/12 mutants, UGS cells (or peroxin KO UGS cells) were collected by centrifugation, washed with PBS, and finally resuspended in FACS buffer (PBS + 1% FBS) for flow cytometry analysis.

Flow cytometry data were acquired using a BD LSRFortessa flow cytometer (BD Biosciences) with FACSDiva software (v8.0). A minimum of 10,000 events were collected per sample. Forward and side scatter parameters were used to gate live, single cells, and fluorescence channels were set to detect GFP (515/20 nm) and PE-Texas Red (610/20 nm). The population of cells positively infected by lentivirus was identified through the PE-Texas Red (mRFP1) channel, and the relative level of peroxisomal matrix protein transport was indicated by the fluorescence intensity in the GFP channel. Data were analyzed using FlowJo software (v10, BD Biosciences).

### Immunofluorescence microscopy

Cells were seeded at a density of 30,000 cells/well on a 14 mm circular glass coverslip in 24-well plates. After 24 hours of growth at 37°C, cells were infected with lentiviruses harboring different mutations of hPEX2/10/12. Immunofluorescence staining was performed 48 hours post-infection. First, the cells were fixed in 4% paraformaldehyde for 30 min and then permeabilized with PBS containing 0.1% NP-40 for 12 min. After blocking in staining buffer (PBS, pH 7.4, plus 1% FBS and 0.1% NaN3) containing 2% BSA at room temperature for 1 hour, the cells were incubated with the primary antibody overnight at 4°C. The next day, cells were washed with PBS and incubated with the Alexa Fluor conjugated secondary antibody at room temperature for 1 hour in dark. Following this step, DAPI staining was performed for two minutes and the samples were mounted using Mounting Medium. Fluorescence confocal microscopy was performed with a laser-scanning confocal microscope (Zeiss LSM880) with 63x/1.40 oil DIC M27 immersion objectives. Fiji software (https://imagej.net/Fiji) was used for image data processing.

### Immunoblotting

Protein samples were separated by SDS–PAGE on 4–20% Bis–Tris gradient gels (M42012C, GenScript) and transferred to PVDF membranes (10600023,Cytiva) using a wet transfer system at 200 mA for 60 min at 4 °C. Membranes were blocked in 5% (w/v) non-fat milk in TBST (20 mM Tris-HCl, 150 mM NaCl, 0.1% Tween-20, pH 7.5) for 1 h at room temperature, then incubated with primary antibodies diluted in blocking buffer overnight at 4 °C. After washing with TBST, membranes were incubated with HRP-conjugated secondary antibodies for 1 h at room temperature. Blots were developed using ECL substrate and imaged with a Amersham ImageQuant AI800 system(Cytiva).

### PEX5 position-shift experiment

PEX5 KO+UGS Cells were seeded at ∼70% confluency in 6-well plates and co-transfected with 4 μg of the various pMiniCMV–PEX5–HA–IRES–mRFP1 plasmids using FuGENE HD at a reagent:DNA ratio of 2.5:1. After 24 hours, cells were split into two fractions: one reseeded into 24-well plates on coverslips for immunofluorescence analysis, and the other passaged into new 6-well plates for flow cytometry and immunoblotting analysis. 48 hours after replating, cells in 6-well plates were harvested and divided into two portions—one analyzed by flow cytometry, and the other lysed for western blotting. For flow cytometry, cells were collected in PBS with 1% FBS and analyzed using BD LSRFortessa. A minimum of 10,000 mRFP1-positive single cells were recorded per sample. GFP fluorescence within this gated population was used to quantify peroxisome matrix import efficiency.

For immunofluorescence, cells were fixed with 4% paraformaldehyde, permeabilized in 0.1% NP-40 and blocked in Blocking buffer. Samples were stained with anti-HA (#2367, CST 1:200) and anti-PMP70 (ab109448,Abcam 1:400) primary antibodies, followed by Alexa Fluor–conjugated secondary antibodies (Abcam, 1:1,000). Images were acquired on a Zeiss LSM880 confocal microscope with a 63× oil objective. For western blotting, PVDF membranes were probed with anti-HA-HRP (#2999, CST), anti-GFP (#M20004S, Abmart), and anti–β-actin (#66009-1-Ig,Proteintech) antibodies (all 1:3,000). Peroxisomal puncta were quantified using Fiji, analyzing ≥30 cells per condition. All quantitative data represent mean ± SEM from three independent experiments. Statistical analysis was performed using one-way ANOVA in GraphPad Prism v9.5 with P-values reported as: n.s. (P > 0.1234), * (P ≤ 0.0332), ** (P ≤ 0.0021), *** (P ≤ 0.0002), **** (P ≤ 0.0001).

### Generation of fluorescence-tagged ubiquitin Cy5-ub

Ubiquitin was cloned into pRSFDuet with an N terminal His-ACG motif. 1 ml of 1 mg/ml His-ACG-ub were mixed with Sulfo-Cy5-E Maleimide (1 μmol, # YM0068, UE) to a final volume of 1.5 ml, and incubated overnight at 4 °C in dark. Labeled ubiquitin was then separated from free Sulfo-Cy5-E Maleimide in a Hi-Trap^TM^ desalting column (#10308996; GE Healthcare) with the equilibration buffer (20 mM HEPES pH7.3, 150 mM NaCl, 1 mM TCEP). Cy5-ub was stored in dark in -80 °C.

### *In vitro* ubiquitination assay

For E2 screening assays, UBA1 (100 nM), E2 (1 μM), Cy5-ub (30 μM), PEX5(1 μM) and hPEX2/10/12^cyto^ (1 μM) were mixed with a supplement of 10X reaction buffer (50 mM ATP, 75 mM MgCl_2_, 500 mM Tris/HCl pH 7.5). This ubiquitination reaction was performed at 37°C for 30 minutes.

To compare the ubiquitination efficiency, UB2D2 was used as the E2 enzyme, and cy5-ub was adjusted to 50 μM. The E3 components included 1 μM of the monomeric protein (hPEX10^cyto^), dimeric protein (hPEX10/12^cyto^), and trimeric protein (hPEX2/10/12^cyto^). The reactions were carried out at room temperature for 1, 3, and 5 minutes. All reactions were initiated by adding the 10X reaction buffer and terminated at various time points using 6X SDS protein loading buffer according to experimental requirements. The samples were analyzed by 4–20% SDS–PAGE and fluorescence scanning at 635 nm with an Amersham™ ImageQuant 800 (Cytiva).

### E2∼ub discharge assay

UB2D2(150 μM) was charged with human UBA1 (100 nM) and Cy5-Ub (150 μM) for 40 min at room temperature in 50 mM Tris-HCl (pH 7.5), 50 mM NaCl, 5 mM MgCl_2_, 0.5 mM TCEP, 5 mM ATP, BSA (1 mg/ml). Charging was stopped by incubating the reaction with 30 mM EDTA for 3-5 min. The loaded UB2D2∼Ub was then mixed with 100 nM hPEX2/10/12^cyto^ supplemented with 100 mM L-lysine in the reaction buffer to carry out the discharge assay at room temperature. Samples of the reaction mixture were taken out at different time points to stop the reaction by adding 6X SDS loading buffer (non-reducing). Samples were analyzed on an 12% SDS-PAGE, fluorescence signals were scanned with an Amersham™ ImageQuant 800 (Cytiva), and E2∼Cy5-Ub signals were quantified using Fiji software.

### Quantification and statistical analysis

All experiments were performed independently at least three times with comparable results. All statistical analyses were performed using GraphPad Prism 9.5, with *P*-values denoted as follows: n.s. (not significant, P > 0.1234), * (P ≤ 0.0332), ** (P ≤ 0.0021), *** (P ≤ 0.0002), and **** (P ≤ 0.0001). Data are presented as mean ± standard error of the mean (SEM), unless otherwise stated. Flow-cytometric data and PMP70 puncta counts (immunofluorescence) were analysed using the same ANOVA procedure.

## Data availability

Atomic coordinates and structure factors for the PEX2^cyto^ /PEX10^cyto^ /PEX12^cyto^ complex have been deposited in the Protein Data Bank (PDB) under accession code 9XVM. The 3D cryo-EM density maps for the PEX2/PEX10/PEX12 complex have been deposited in the Electron Microscopy Data Bank (EMDB) under accession code EMD-67290, and the corresponding atomic coordinates have been deposited in the PDB under accession code 9XVL. All other data supporting the findings of this study are available from the corresponding author upon reasonable request.

## Acknowledgments

We would like to thank the Molecular Imaging Core Facility (MICF) and the Molecular and Cell Biology Core Facility (MCBCF) at ShanghaiTech for providing technical support. This study is supported by National Natural Science Foundation of China (32470746 to M.Z.), and Shanghai Frontiers Science Center for Biomacromolecules and Precision Medicine at ShanghaiTech University (to M.Z. & S.Z.). This manuscript benefited from AI (ChatGPT) - assisted editing for grammar and clarity.

