## supplementary figures and tables for "Role of an asymmetric RING trimer in peroxisomal protein import"

### Supplementary Fig. 1

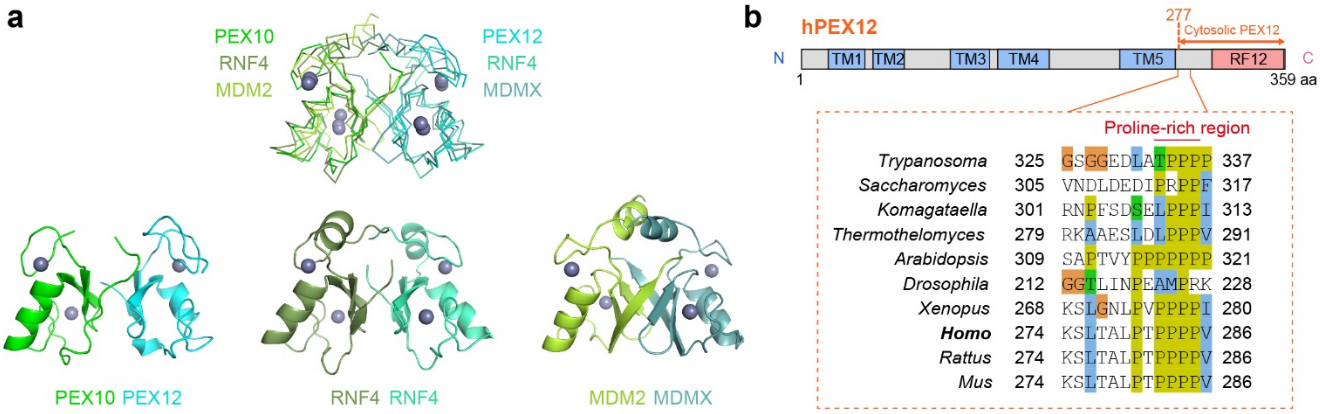

**Supplementary Fig 1. Structural comparison of the RING dimers and sequence conservation of the PEX12 proline-rich segment**.

**(a)** Structural comparison of the PEX10/12 RING dimer with canonical RING dimers. The PEX10/12 RING dimer (green and light blue) is isolated from the $PEX2/10/12^{cyto}$ trimer structure. The RNF4 homodimer (light green and blue) is derived from PDB 2XEU, while the MDM2/MDMX heterodimer (dark green and cyan) is derived from PDB 5MNJ. The three-structure alignment is shown in lines.

**(b)** Domain schematic of human PEX12 showing the transmembrane regions (TM1-TM5), and C-terminal RING finger domain (RF12). The proline-rich segment upstream of RF12 is shown in detail. Multiple sequence alignment of this region across diverse eukaryotes was performed using MUSCLE (default settings) in JalView[1], and colored according to ClustalX conservation scheme. The polyproline stretch is highly conserved among vertebrates.

### Supplementary Fig. 2

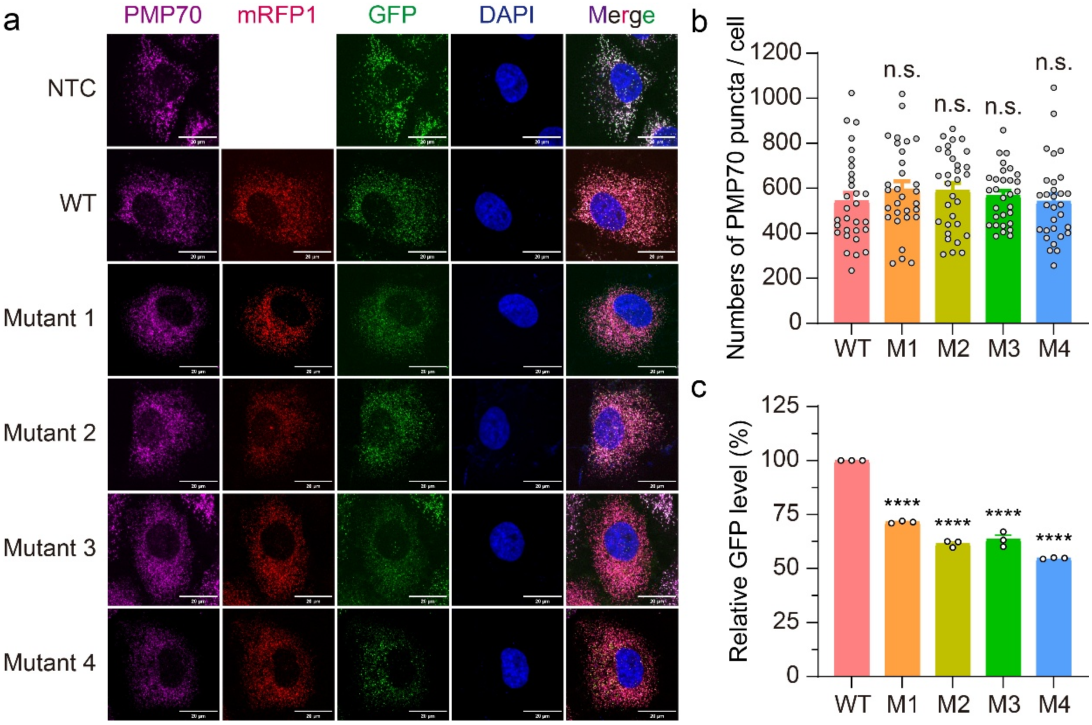

**Supplementary Fig 2. RING-trimer-disrupting mutations do not change peroxisome abundance but impair protein import.**

**(a)** Confocal fluorescence microscopy of cells transfected with WT or Mutant variants, showing exogenously expressed PEX proteins are localized on peroxisomes. Images show peroxisomes (PMP70, magenta), tricistronic expression reporter (PEX2-mRFP1, red), peroxisomal matrix protein (Ub-GFP-SKL, green), and nuclei (DAPI, blue). Scale bar, 20 μm.

**(b)** Quantification of PMP70 puncta numbers in (a). From left to right, sample sizes (number of cells) were 30, 30, 31,30 and 30. Data are shown as mean ± SEM. Statistical significance was determined using one-way ANOVA with Dunnett’s tests compared to WT-expressing cells (n.s., $p = 0.6252$ (M1), 0.6818 (M2), 0.9657 (M3), 0.999 (M4)). Experiments were repeated independently three times with similar results.

**(c)** Quantification of relative GFP levels for experiments in main Fig. 2c. Data are presented as mean ± SEM ($n = 3$ biological replicates). Statistical significance was determined by one-way ANOVA with Dunnett’s tests compared to WT-expressing cells (****$p < 0.0001$).

### Supplementary Fig. 3

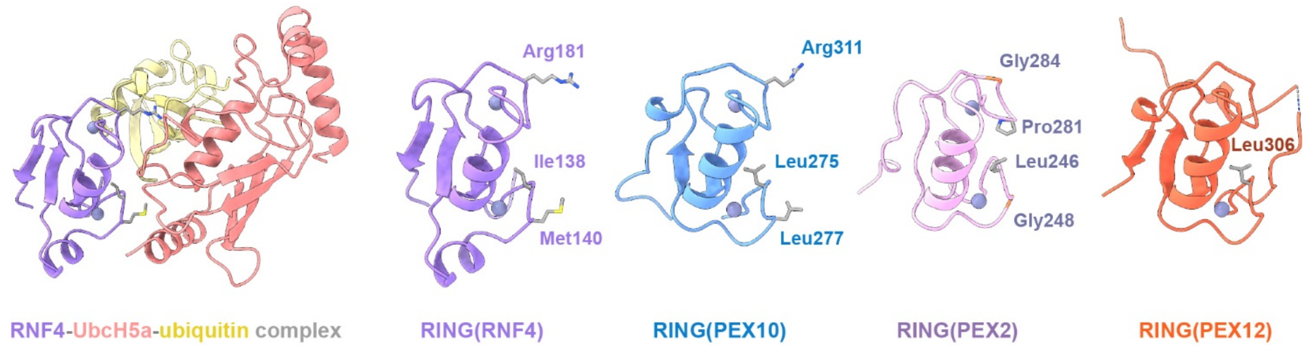

**Supplementary Fig 3. Structural comparison of putative E2-binding surfaces in the PEX10, PEX2 and PEX12 RING domains.**

The crystal structure of the RNF4-UbcH5a-ubiquitin complex (PDB ID: 4AP4; far left) serves as a reference for identifying putative E2-interacting residues in peroxin RING domains. RNF4, UbcH5a, and ubiquitin are shown in purple, salmon, and yellow, respectively. Individual peroxin RING domains are shown to the right, with selected residues depicted as sticks and labelled.

### Supplementary Fig. 4

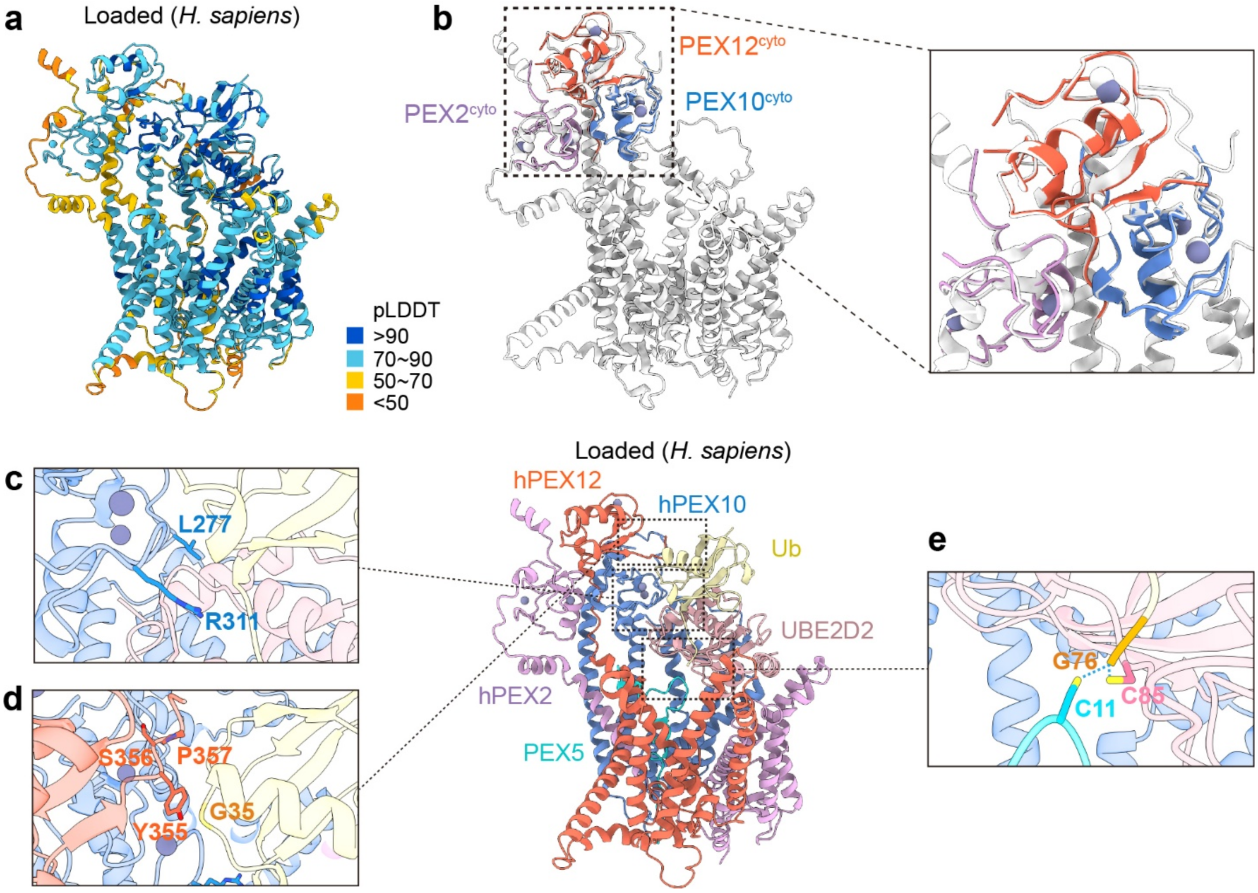

**Supplementary Fig 4. AlphaFold 3 model of the loaded human PEX2/10/12 complex.**

**(a)** AlphaFold3-predicted structure of the human PEX2/PEX10/PEX12/UBE2D2/Ub/PEX5 complex, colored by per-residue predicted local distance difference test (pLDDT) confidence scores (dark blue, pLDDT >90; cyan, 70~90; yellow, 50~70; orange, <50). The loaded conformation has ipTM = 0.74 and pTM = 0.76.

**(b)** Structural alignment of the AlphaFold3-predicted full-length human PEX2/10/12 model (gray) with the crystal structure of the PEX2/10/12$^{cyto}$ trimer (colored). The two structures were aligned with a root-mean-square deviation (RMSD) of 0.37 Å over 57 pruned atom pairs.

**(c)** Close-up of the region surrounding PEX10 Leu277 and Arg311 in the model in **a**. The central overview shows the same model colored by component, with dashed boxes and connecting lines marking the regions enlarged in **c-e**.

**(d)** Close-up of the predicted PEX12-Ub interface in the model shown in **a**, highlighting PEX12 Tyr355, Ser356 and Pro357 and Ub Gly35. For clarity, the view is rotated relative to the central overview, and the E2 enzyme UBE2D2 is omitted from this view.

**(e)** Close-up of the predicted active site region in the model in **a**, showing the relative positions of PEX5 Cys11 (cyan), UBE2D2 Cys85 (pink) and the C-terminal Gly76 of Ub (yellow).

### Supplementary Fig. 5

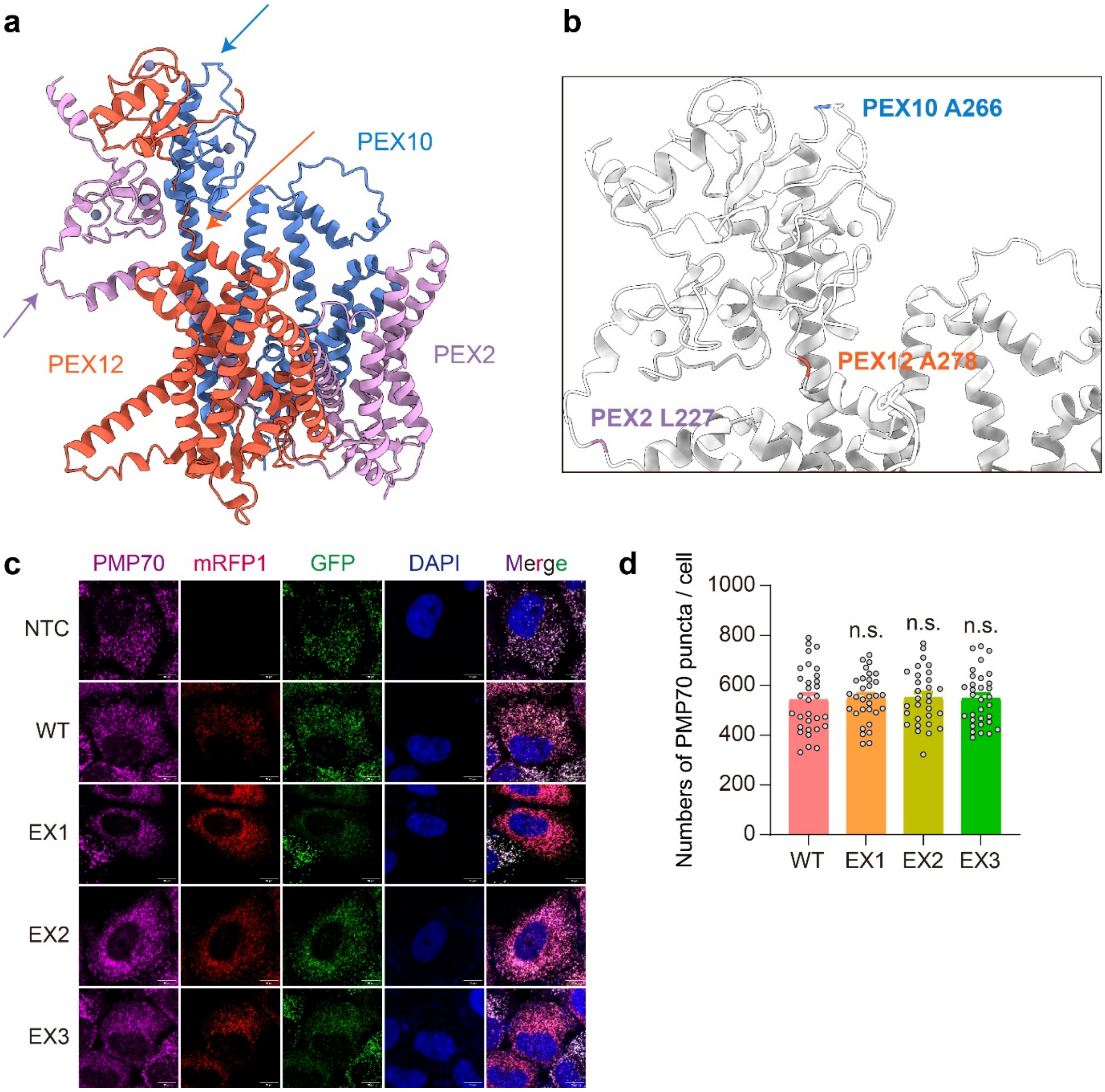

**Supplementary Fig 5. Effect of PEX2/10/12 linker extension on peroxisomal protein import and peroxisome abundance.**

**(a)** Structural model of the full-length human PEX2/PEX10/PEX12 transmembrane complex, with the position for linker insertion highlighted. These insertions are positioned in the predicted flexible loop regions of PEX2 (plum), PEX10 (cornflower blue), and PEX12 (tomato), based on AlphaFold3 predictions, to minimize potential disruption to functional domains.

**(b)** Zoomed-in view of the linker insertion sites. Linkers were placed betwwen residues 227 and 228 in PEX2, 266 and 267 in PEX10, and 278 and 279 in PEX12.

**(c)** Confocal fluorescence microscopy of cells transfected with WT or linker variants. Images show peroxisomes (PMP70, magenta), tricistronic expression reporter (PEX2-mRFP1, red), peroxisomal matrix protein (Ub-GFP-SKL, green), and nuclei (DAPI, blue). Scale bar,

10 µm.

**(d)** Quantification of PMP70 puncta numbers in (c). From left to right, sample sizes (number of cells) were 31, 31, 30 and 32. Data are shown as mean ± SEM. Statistical significance was determined using one-way ANOVA with Dunnett’s tests compared to WT-expressing cells (n.s., $p = 0.9887$ (EX1), 0.9815 (EX2), 0.9968 (EX3)). Experiments were repeated independently three times with similar results.

### Supplementary Fig. 6

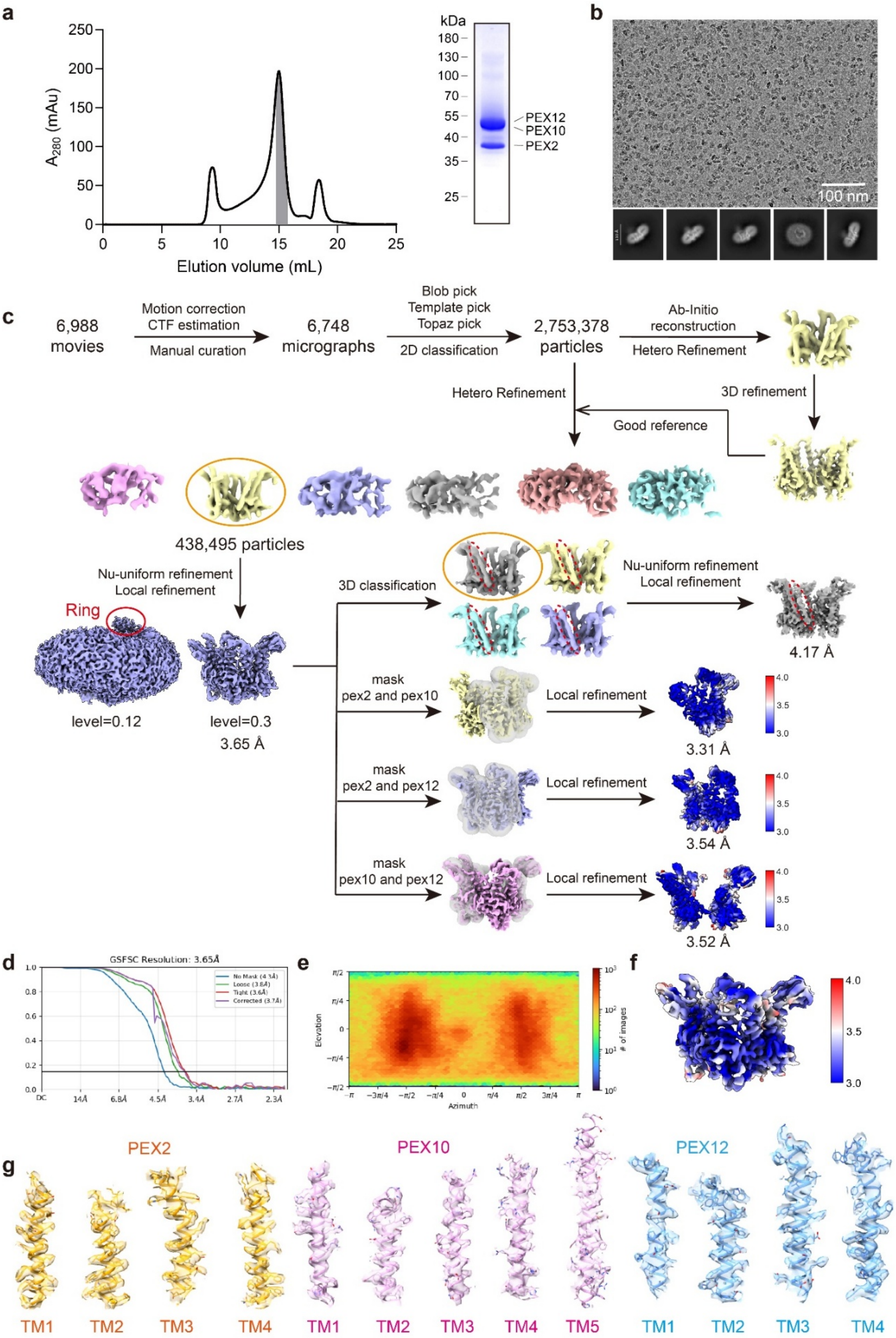

**Supplementary Fig 6. Purification and data processing of human PEX2/10/12 EM structure.**

**(a)** Purification of human PEX2/10/12 complex. Representative size-exclusion chromatography (SEC) profile of PEX2/10/12 on a Superose 6 Increase 10/300 GL column.

The peak fractions used for this study are highlighted in gray and were analyzed by SDS-PAGE (right panel).

**(b)** Representative cryo-EM image and 2D class averages of human PEX2/10/12 complex. Scale bar, 100 nm

**(c)** Cryo-EM data processing workflow. Further details are provided in the Methods. Ring-region density is poor and only apparent at low contour levels, highlighted with a red ellipse.

**(d)** Fourier shell correlation (FSC) curves of human PEX2/10/12 complex, obtained from CryoSPARC

**(e)** Final particle angular distribution of the human PEX2/10/12 complex following non-uniform refinement in CryoSPARC.

**(f)** Local resolution of the PEX2/10/12 cryo-EM map, colored according to local resolution, as calculated in CryoSPARC.

**(g)** Cryo-EM density of the transmembrane helices of PEX2/10/12, colored in yellow, pink, and blue, respectively.

### Supplementary Fig. 7

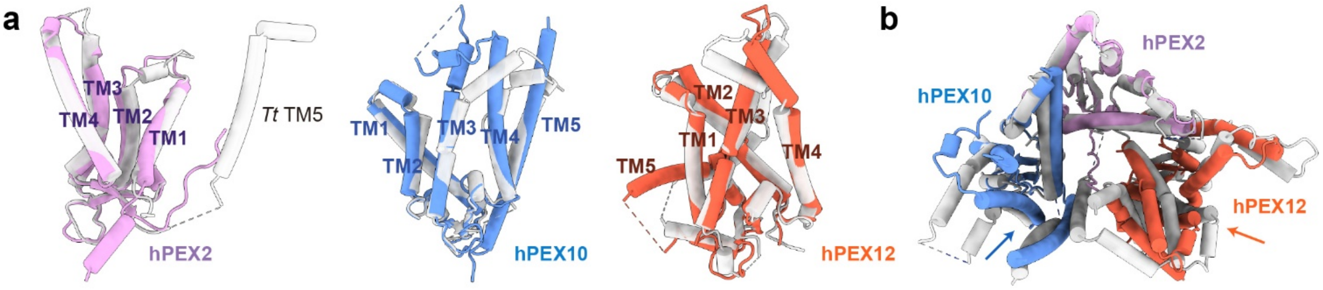

**Supplementary Fig 7. Structural comparison of the transmembrane regions of the human and *T. thermophilus* PEX2/10/12 complexes**

**(a)** Pairwise structural alignment of individual transmembrane domains from human PEX2, PEX10 and PEX12 with their corresponding Tt homologues. The RMSD values are 0.89 Å for PEX2, 0.99 Å for PEX10 and 1.13 Å for PEX12.

**(b)** Alignment of the human and Tt transmembrane regions using PEX2 as the reference. In this PEX2-referenced alignment, the RMSD values for PEX12 TM and PEX10 TM are 5.64 Å and 5.30 Å, respectively.

### Supplementary Fig. 8

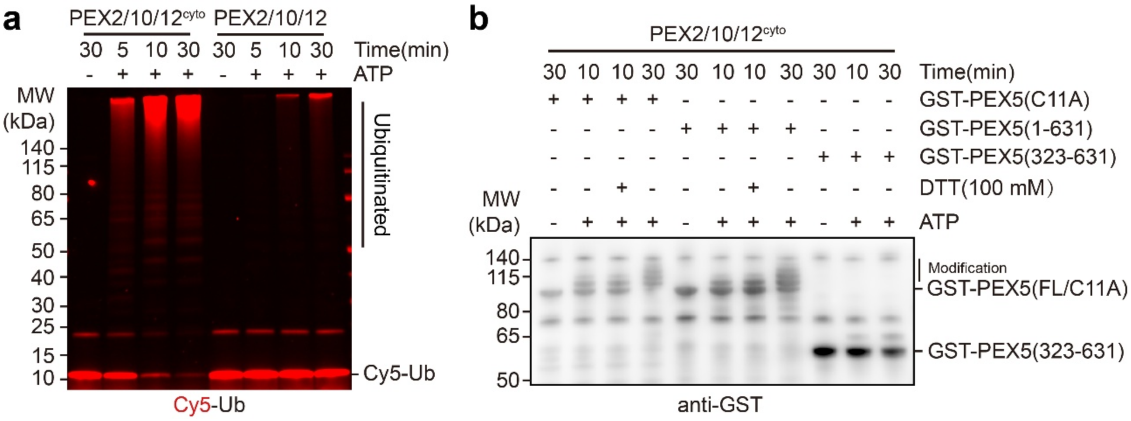

**Supplementary Fig 8. RING trimer activity is inhibited in the full-length protein complex and it mediates PEX5 ubiquitination independent of Cys11 in vitro.**

**(a)** Representative Cy5-labelled in vitro ubiquitination assay comparing purified PEX2/10/12$^{cyto}$ RING trimer with the full-length PEX2/10/12 complex. Reactions were performed in the presence or absence of ATP for the indicated times.

**(b)** In vitro ubiquitination of GST fused full-length PEX5 (residues 1–631), C11A mutant and the C-terminal TRP repeat (residues 323–631) by PEX2/10/12$^{cyto}$. Reaction times and the presence or absence of ATP and dithiothreitol (DTT; 100 mM) are indicated. Reaction products were analyzed by immunoblotting with an anti-GST antibody.

### Supplementary Fig. 9

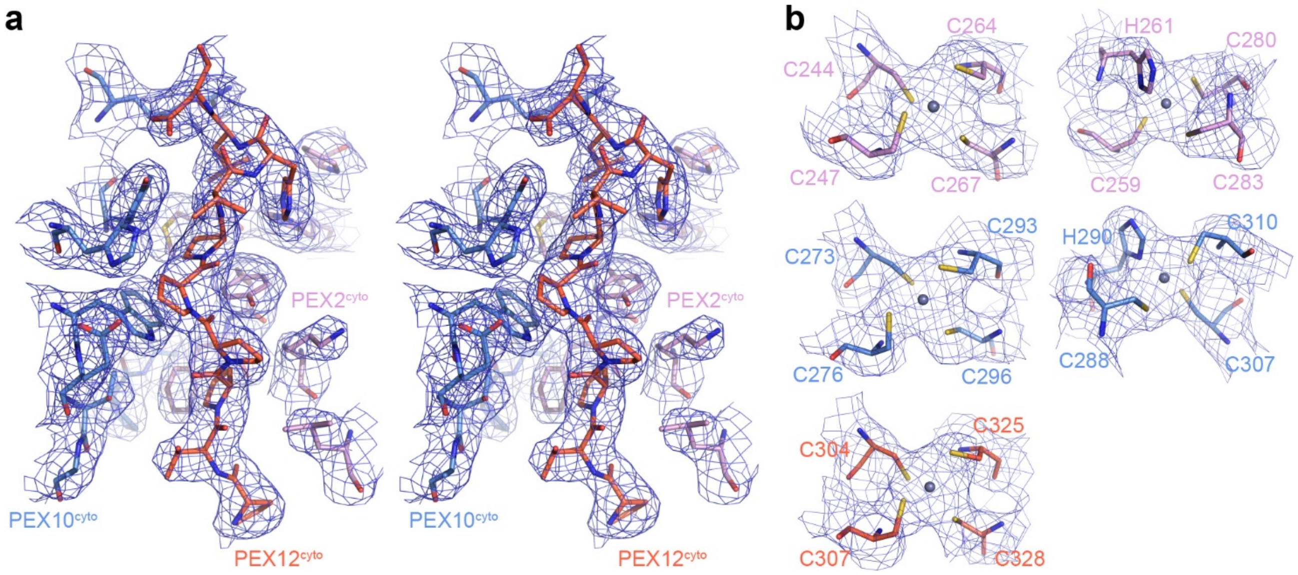

**Supplementary Fig 9. Representative composite omit maps of the PEX2/10/12$^{cyto}$ complex.**

**(a)** Stereo view of the interaction interface of the PEX2/10/12$^{cyto}$ complex.

**(b)** Close-up views of $Zn^{2+}$-coordinating Cys/His clusters in PEX2$^{cyto}$, PEX10$^{cyto}$, and PEX12$^{cyto}$. The maps are shown as blue mesh and contoured at 1.0 s level. Zinc ions are shown as gray spheres, and coordinating residues are shown as sticks.

**Supplementary Table 1. Data collection and refinement statistics for the crystal structure of the human $PEX2^{cyto}/PEX10^{cyto}/PEX12^{cyto}$ complex.**

| | $PEX2^{cyto}/PEX10^{cyto}/PEX12^{cyto}$ |
| --- | --- |
| **PDB code** | 9XVM |
| **Data collection** | |
| Space group | $P4_22_12$ |
| Cell dimensions | |
| a, b, c (Å) | 77.7, 77.7, 98.1 |
| α, β, γ (°) | 90.0, 90.0, 90.0 |
| Resolution (Å) | 50.0 - 2.70 (2.80 - 2.70) [a] |
| Observed reflections | 211,246 |
| Unique reflections (I / σ (I) > 0) | 8,809 (852) |
| $R_{merge}$ (%) [b] | 17.2 (200.1) |
| *I* / σ (*I*) | 24.5 (2.0) |
| Completeness (%) | 100.0 (100.0) |
| Redundancy | 24.0 (19.8) |
| $CC_{1/2}$ | 0.99 (0.68) |
| **Refinement** | |
| Resolution (Å) | 50.0 - 2.70 |
| No. reflections | |
| Working set | 13,409 |
| Test set | 1,348 |
| $R_{work}$ / $R_{free}$ (%) [c] | 19.1 / 25.2 |
| No. atoms | |
| Protein | 1,518 |
| Metal ion | 5 |
| Water | 8 |
| B-factors ($Å^2$) | |
| Protein | 36.5 |
| Metal ion | 38.2 |
| Water | 30.5 |
| R.m.s. deviations | |
| Bond lengths (Å) | 0.010 |
| Bond angles(°) | 1.13 |
| Ramachandran plot (%) | |
| Favored | 90.1 |
| Allowed | 9.9 |

[a] Numbers in parentheses represent the highest resolution shell.

[b] $R_{merge} = \sum hkl \sum i|Ii(hkl) - <I(hkl)>|/\sum hkl \sum iIi(hkl)$.

[c] $R = \sum hkl||Fo| - |Fc||/\sum hkl|Fo|$.

**Supplementary Table 2. Cryo-EM data collection，refinement and validation statistics of the human PEX2/PEX10/PEX12 complex.**

| | PEX2/PEX10/PEX12 |
|---|---|
| **PDB code** | 9XVL |
| **EMD code** | 67290 |
| **Data collection and processing** | |
| Magnification | x81,000 |
| Voltage (kV) | 300 |
| Electron exposure ($e^-/Å^2$) | 48 |
| Defocus range (μm) | -1.0 to -2.0 |
| Pixel size (Å) | 0.5275 |
| Symmetry imposed | C1 |
| Initial particle images (no.) | 2,757,378 |
| Final particle images (no.) | 438,495 |
| Map resolution (Å) | 3.65 |
| FSC threshold | 0.143 |
| Map resolution range (Å) | 2.5-6.5 |
| **Refinement** | |
| Initial model used (PDB code) | |
| Map sharpening B factor ($Å^2$) | 199.3 |
| Model composition | |
| Non-hydrogen atoms | 5316 |
| Protein residues | 656 |
| Ligands | 0 |
| *B* factors ($Å^2$) | |
| Protein | 43.98/179.85/93.11 |
| Ligand | |
| *R.m.s.* deviations | |
| Bond lengths (Å) | 0.005 |
| Bond angles (°) | 0.776 |
| **Validation** | |
| MolProbity score | 1.80 |
| Clashscore | 12.18 |
| Poor rotamers (%) | 0.89 |
| Ramachandran plot | |
| Favored (%) | 96.75 |
| Allowed (%) | 3.25 |
| Disallowed (%) | 0 |
